# Identification of folded proteins via nanopore measurement of their shape

**DOI:** 10.64898/2026.12.28.777008

**Authors:** Behzad Mehrafrooz, Kumar Sarthak, Aleksei Aksimentiev

**Affiliations:** Department of Physics, University of Illinois at Urbana–Champaign; Urbana, IL 61801, USA; Beckman Institute for Advanced Science and Technology, University of Illinois at Urbana–Champaign; Urbana, IL 61801, USA; Center for Biophysics and Quantitative Biology, University of Illinois at Urbana–Champaign; Urbana, IL 61801, USA

## Abstract

Tandem mass spectrometry achieves precise identification of proteins by breaking them down into fragments and matching the fragments’ mass-to-charge ratios to a reference database. Nanopore sequencing aims to identify individual proteins by database-matching the ionic current pattern produced by the nanopore passage of an unfolded polypeptide chain. Neither approach, however, makes use of what gives proteins their biological purpose—their unique 3D shape. Here, we computationally demonstrate a proteome-scale protein identification method that relies on the protein shape dependence of the nanopore blockade current. Our computational analysis of *E. coli* proteome shows that stochastic rotation of a folded protein within a nanopore trap produces a unique distribution of conductance values, sufficient to not only determine the protein’s molecular weight or its general shape but also to identify the protein from a library of thousands of candidates. Further, we demonstrate that a conductance distribution measurement can detect the enzymatic state of a folded protein, its activation upon a post-translational modification, and, if the protein is not in the reference library, mark it as an intruder. We chart the signal-to-noise and bandwidth requirements for translating the identity-by-shape concept into practice, which promise to bring a general, non-destructive, and single-molecule analysis of the proteome to biological scales.

---

As primary actors of cellular processes, proteins derive their biological functions from their complex three-dimensional (3D) structures.^1^ Yet, cell-scale protein identification methods remain largely “structure-blind”.^2^ Standard bottom-up proteomics, *e.g.*, tandem mass spectrometry, relies on the proteolytic digestion of proteins into peptides, effectively removing the structural context from the measurement.^3^ While such methods provide precise chemical identification, they lose information critical to defining the biological states of the proteins and inherently lack single-molecule sensitivity necessary to detect and characterize minority populations.^4^ Aiming to fill these technology gaps, the search is ongoing for high-throughput and label-free methods capable of identifying individual proteins in their native, biological states.^5–7^

One such technology is nanopore sensing, where the chemical structure of an analyte is determined from its blockade current signature as it translocates through a nanopore.^8^ Originally developed^9^ and commercialized^10^ for DNA sequencing, the applications of nanopore sensing have now expanded to the proteome.^11^ Similar to nucleic acid analysis, motion of a synthetic polypeptide chain through a nanopore was found to generate blockade current signatures that are sensitive to a single amino acid substitution.^12–14^ Prolonged confinement of individual amino acids within a nanopore volume, realized either through attachment to a polycationic carrier^15^ or a nickel binding site,^16^ enabled accurate identification of the amino acid type. Nanopore identification of full-length proteins was demonstrated by enzymatic fragmentation of the proteins into peptide fragments,^17^ and by flow-assisted translocation of chemically unfolded native^18, 19^ or DNA oligo-tagged^20^ proteins. At the same time, nanopore analysis of folded proteins has progressed from pioneering exploration^21^ to characterization of protein size,^22, 23^ shape,^22, 24–26^ dipole moment,^25^ conformational transitions,^24, 27^ and enzymatic reactions.^28, 29^ Critical to enabling such analyses were methods to extend the residence time of folded proteins within nanopores, such as coating a solid-state nanopore with a lipid membrane,^30^ blocking the pore by a DNA origami ball,^24^ or transient trapping via reversible covalent bonds.^31^ The recently characterized ultra-wide biological channels^32–34^ can accommodate folded proteins up to 0.8 MDa^34^—a threshold that encompasses the vast majority of the known proteome.

Here, we computationally evaluate the feasibility of identifying folded proteins by measuring an ensemble of ionic current blockade values produced by stochastic rotation of the trapped protein within a nanopore. We show that such an ionic current blockade distribution sensitively depends on the protein shape, allowing protein identification under experimental noise conditions. Further, we show that our shape-based identification method is sensitive enough to resolve subtle intra-protein conformational states, including ligand-binding apo–holo pairs and activation states driven by post-translational modifications.

## Distribution of blockade conductance contains information about protein shape

To generate a blockade conductance distribution of a folded protein, an all-atom model of the protein was placed within a 12 *×* 12 *×* 12 nm^3^ volume of 1 M KCl electrolyte, sampled across 5,000 random orientations (Fig. 1a). For each protein orientation, the ionic current along one axis of the volume was calculated using the steric exclusion model (SEM),^35^ a continuum computational method that approximates the all-atom configuration of the protein and the surrounding solvent using an angstrom-resolution ion conductivity map. The resulting current value was divided by the voltage to obtain the volume’s conductance, *G*, which was subtracted from the volume’s conductance in the absence of the protein, *G*_0_, to obtain the conductance difference, Δ*G* = *G*_0_ *− G*. Figure 1b shows the distribution of Δ*G* values over 5,000 random orientations of CPH4 synthase.^36^ Sorting the resulting Δ*G* values into 50 bins produces a conductance distribution (Fig. 1b). Increasing the number of protein orientations beyond 5,000 did not substantially alter the shape of the distribution (Supplementary Figs. 1 and 2).

**Fig. 1:**
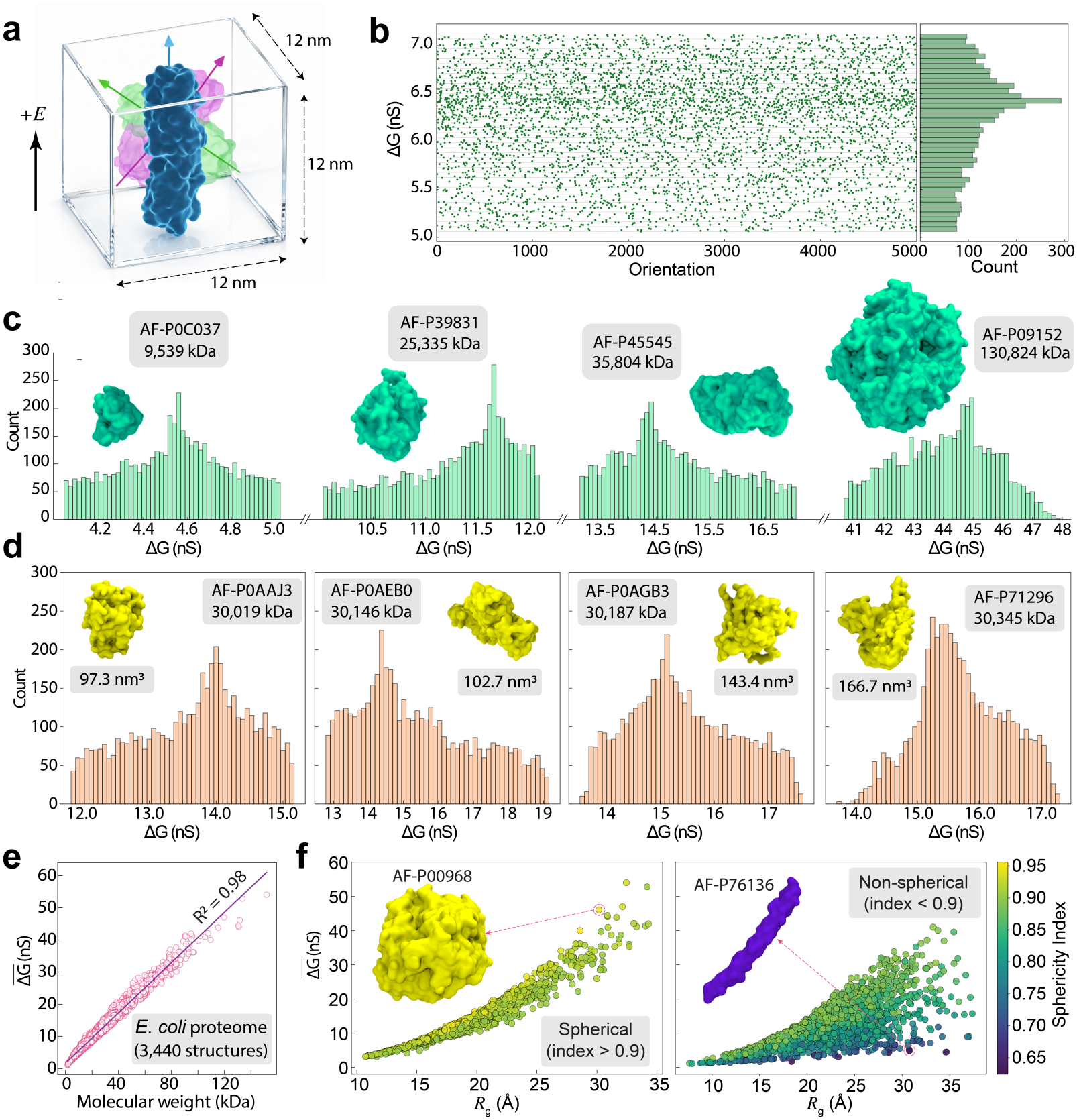
Blockade conductance distributions across the *E. coli* proteome. a, System for measuring a protein’s conductance distribution. A protein (blue, CPH4 synthase / AF-P65870) is confined within a volume of electrolyte. An external electric field generates the ionic current through the volume. As the protein stochastically rotates within the volume, it modulates the ionic current. **b,** Blockade conductance for 5,000 orientations of CPH4 computed using SEM.^35^ The blockade conductance is defined as (*I*_o_*−I*_b_)*/V*, where *I*_o_ and *I*_b_ are open and blockade currents, respectively, and *V* is the applied voltage. The distribution of the blockade conductance, shown on the right, contains information about the protein shape. Hereafter, all histograms are constructed to have exactly 50 bins. **c,** Conductance distributions for four proteins of increasing molecular weight. AlphaFold IDs, molecular weights, and the protein shapes are shown in the inset. **d,** Conductance distributions of four proteins with almost identical molecular weights but different 3D shapes. **e,** Mean blockade conductance of 3,440 proteins of *E. coli* proteome plotted against their molecular weight. The dashed line indicates a linear fit with a slope of 0.4 nS/kDa. **f,** Radius of gyration versus mean blockade conductance for spherical (left, 1,539 structures) and non-spherical (right, 1,901 structures) proteins. Representative spherical (yellow) and non-spherical (purple) shapes are shown in each panel. The color of each symbol indicates the sphericity index.

The above computational workflow mimics a measurement of ionic current through a nanopore blocked by a trapped protein that can undergo rotational dynamics. The timescale of protein reorientation depends on the protein size but typically remains below several microseconds for free rotational diffusion (Supplementary Fig. 3a). The timescale needed to determine the conductance histogram with a 1% error is two orders of magnitude larger (Supplementary Fig. 3b and c), under ideal conditions. Both timescales are well within the capability of existing nanopore traps.^22, 24, 37^ As a validation of our computational approach, we calculated the blockade conductance distributions for the four proteins characterized by the NEOtrap experiments,^24^ finding the simulated and experimental distributions in good agreement with one another (Supplementary Fig. 4). Repeating our conductance distribution calculations for four arbitrary proteins of increasing molecular weight (MW) produced the expected shift of the relative conductance blockade values (Fig. 1c). Notably, very different conductance distributions were obtained for four proteins of nearly identical MW but distinct 3D shapes (Fig. 1d). This result demonstrates that the blockade conductance distribution is a rich, multiparametric signature sensitive to 3D geometry. This sensitivity is rooted in the physical principle of the measurement: the magnitude of the conductance blockade strongly correlates with the protein’s cross-sectional area (Supplementary Fig. 5).

Next, we used our computational workflow to generate a blockade conductance dataset for 3,440 proteins from the *E. coli* proteome, sourced from AlphaFold^38^ after filtering for size (longest dimension *<* 11.5 nm) and prediction confidence (pLDDT*>* 80%). The mean conductance blockade was found to scale linearly with the protein MW (Fig. 1e). Normalized by the open pore conductance, the slope of the Δ*G/G*_0_ versus MW dependence (0.19%/kDa) agrees well with the experimental value of 0.13 *±* 0.01%/kDa measured using the electro-osmotic trap,^24^ and is inversely proportional to the pore size (Supplementary Fig. 6). A more complex dependence was observed when the mean conductance blockade was plotted as a function of the protein’s radius of gyration, *R*_g_ (Fig. 1f). For nearly spherical proteins (sphericity index *>* 0.9; see Methods for definition), *R*_g_ and Δ̅*G̅* are strongly correlated, as expected for simple geometries (Fig. 1f, left). The mean conductance blockade of nonspherical proteins is generally lower than those of nearly spherical ones (Fig. 1f, right). This deviation from the spherical baseline increases as sphericity decreases, demonstrating that the conductance distribution is modulated by the protein geometry, not just by its overall mass or *R*_g_.

### Prediction of protein shape from distribution of blockade conductance

To assess the predictability of a protein’s shape from its blockade conductance distribution, we first used linear regression^39^ to estimate a protein’s MW from its average blockade conductance. Using 80/20 train–test splits repeated 25 times, MW was predicted with high precision (*R*^2^ *∼* 0.97), indicating that the mean conductance captures most of the mass information (Fig. 2a). Predicting the radius of gyration proved to be more challenging, as proteins of similar MW can have widely varying *R*_g_ (Fig. 2b). Linear regression on the average conductance alone yielded poor accuracy (*R*^2^ *∼* 0.47, Supplementary Fig. 7), reflecting the limited shape information contained in the distribution’s mean.

**Fig. 2:**
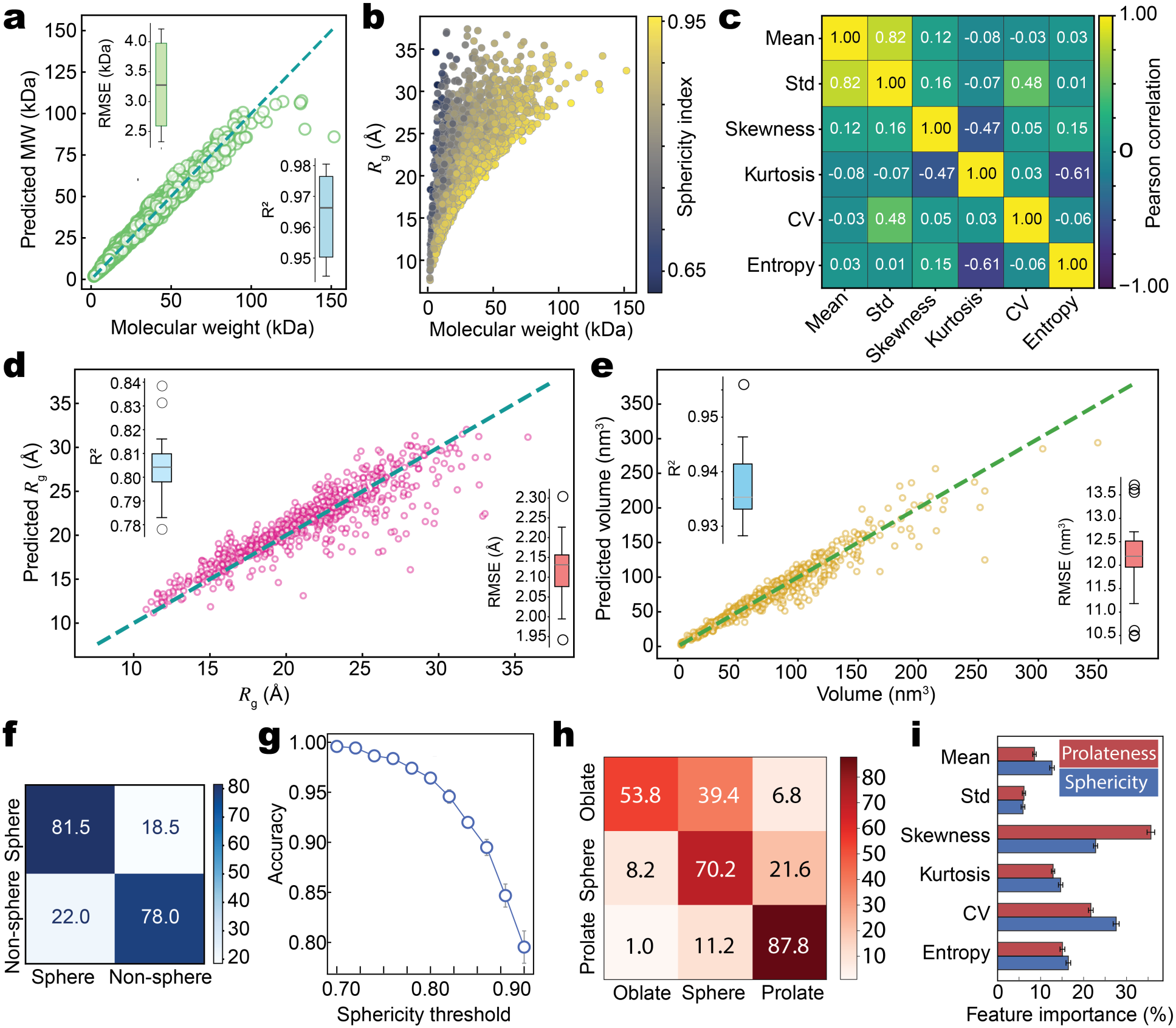
Prediction of protein shape from nanopore conductance distribution. a, Molecular weight for a randomized test set (20% of the total 3,440 proteins) predicted using a linear regression model^39^ trained on the remaining 80% of the data. The prediction was based solely on the mean conductance blockade. Here and elsewhere, the root mean squared error (RMSE) and the *R*^2^ values were computed over 25 random train/test splits, unless specified otherwise. **b,** Radius of gyration versus molecular weight of the 3,440 proteins, colored by each protein’s sphericity index. **c,** Correlation matrix for six statistical features of the conductance distributions selected from a larger feature set (Supplementary Fig. 10). **d–e,** Predicted radius of gyration (d) and volume (e) for 20% of the 3,440 proteins obtained via a CatBoost model^40^ trained on the remaining 80% of the data. These predictions were based on the six statistical features defined in panel c. **f,** Confusion matrix for sphericity index predictions using CatBoost and the six statistical features. **g,** Sphericity prediction accuracy as a function of the threshold used to separate spherical from non-spherical proteins. **h** Confusion matrix for sphericity index, oblateness, and prolateness predictions using CatBoost and the six statistical features. **i,** Importance of each statistical feature for the prediction of protein shapes. Error bars were computed using results from 25 random train/test splits.

To capture the shape-dependent variations missed by the mean blockade conductance analysis, we turned our attention to the full shape of the histograms. To gain intuition, we calculated the blockade conductance signatures for five model spheroids ranging in shape from perfectly spherical to oblate and prolate (Supplementary Fig. 8). We found that the skewness of the blockade conductance histograms strongly correlates with the object’s sphericity. Thus, while a conductance histogram of a sphere consists of a single bin, the histograms from the prolate and oblate objects exhibit negative and positive skew, respectively, *i.e.*, their histograms’ maxima are shifted to the left or to the right.

Among the following ten popular statistical descriptors of 1D distributions: the mean, standard deviation, skewness, kurtosis, coefficient of variation (CV), entropy, minimum, range, median absolute deviation, and interquartile range (Supplementary Fig. 9), the first six were minimally correlated (Pearson correlation *<* 0.9) with each other in describing the statistical properties of the *E. coli* conductance dataset (Fig. 2c; Supplementary Fig. 10). Using these six descriptors, a CatBoost regression model^40^ achieved the highest accuracy in predicting *R*_g_ (*∼*81%, Fig. 2d), substantially outperforming linear regression and other standard models (Supplementary Fig. 11). Applying the same methodology to protein volume, we achieved an even higher prediction precision of *∼*94% (Fig. 2e), indicating that the blockade histogram indeed encodes rich structural information. Further, a CatBoost classifier trained on the same six features identified spherical / non-spherical proteins with 81 / 78 % accuracy (Fig. 2f), for a rather strict sphericity threshold of 0.9. The classification accuracy increased considerably as we lowered the sphericity threshold from 0.9 to 0.7 (Fig. 2g) and did not depend considerably on the machine learning model used (Supplementary Fig. 12). Separating nonspherical objects into prolate and oblate classes (see Methods) revealed that prolateness can be predicted with much higher accuracy (88%) than oblateness (54%), (Fig. 2h). Feature importance analysis identified skewness and the coefficient of variation as the dominant descriptors of this classification (Fig. 2i).

To assess whether predicted values of the radius of gyration (*R*_g_, *±*2.1 Å), volume (*±*12.2 nm^3^), and MW (*±*3.2 kDa) are sufficient to uniquely identify a protein, we evaluated the population of protein species within the three-dimensional feature space defined by these parameters. The space was discretized into voxels corresponding to the measurement uncertainties, and the number of proteins within each voxel was counted (Supplementary Fig. 13). While some regions of the space, particularly those occupied by non-spherical proteins, exhibited relatively low protein density and hence higher uniqueness, almost no voxel achieved a uniqueness score of one across the entire proteome. These results indicate that, although *R*_g_, volume, and MW provide substantial discriminatory power, they are insufficient as standalone descriptors for unambiguous protein identification.

### Identification of a folded protein from its blockade conductance distribution

We hypothesized that a robust strategy for unambiguous identification of proteins must leverage the entire conductance distribution (Fig. 3a). To test this, we assessed the distinctiveness of all 3,440 distributions using the earth mover’s distance^41^ (EMD), also known as the Wasserstein distance, to quantify the similarity between an unknown protein’s distribution and all entries in our reference database. The EMD metric calculates the minimum cost required to transform one distribution into another (Fig. 3b). In the absence of noise, EMD could successfully and robustly identify all 3,440 unique proteins in the database because no two conductance distributions were the same (Supplementary Fig. 14). The high fidelity of EMD metrics is critically enabled by its acute sensitivity to the mean of the compared distributions (Fig. 3c), a feature correlated with MW. We illustrate this sensitivity by comparing the distribution of a single protein to the entire database (Supplementary Fig. 15), finding the small EMD values localized to proteins of similar MW. This high sensitivity to MW allows the EMD metric to effectively rule out dissimilar proteins before comparing the finer, shape-based details of the distributions.

**Fig. 3:**
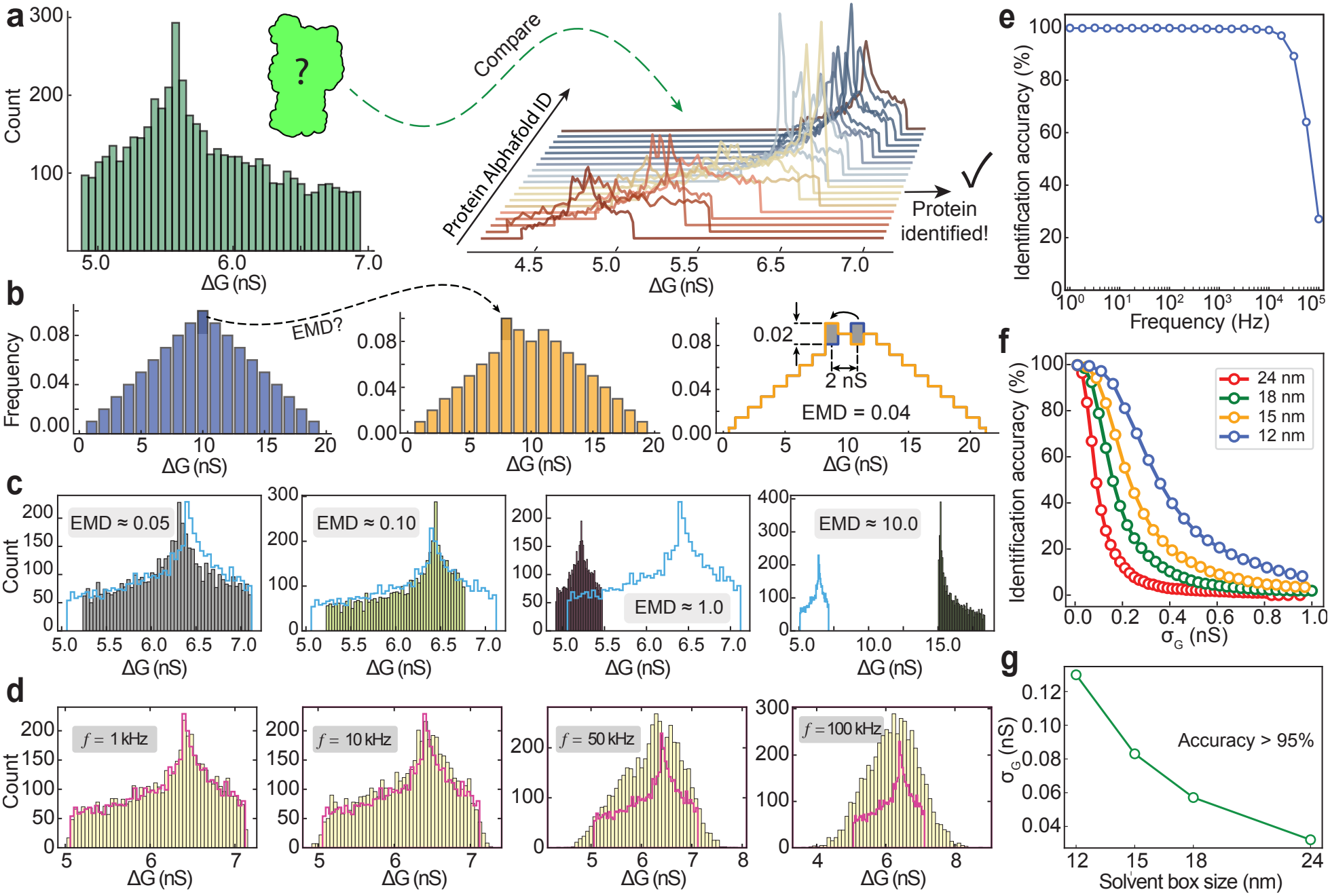
Protein identification from its conductance distribution. a, Schematic of the identification method, where a conductance distribution from a protein analyte is checked against a reference database. **b,** Illustration of the Earth Mover’s Distance (EMD) calculation,^41^ showing how differences between two histograms are quantified. In this particular example, the two histograms differ by the height of two bins. **c,** Comparison of the analyte distribution (blue) with four other distributions having different shapes and mean values. The corresponding EMD score is indicated in each plot. **d,** Effect of noise on the distribution of blockade conductance. At each frequency, the noise term was added to the idealized conductance distribution according to the experimental power spectral density (PSD) reported in Ref. 37. **e,** Identification accuracy as a function of noise frequency for a 12 nm pore. **f,** Protein identification accuracy as a function of noise amplitude (*σ_G_*) added to the conductance signal for several effective nanopore dimensions. **g,** Maximum allowable noise amplitude required for 95% protein identification accuracy.

In a nanopore measurement, the idealized *in silico* distributions are smeared out by the experimental noise.^42, 43^ To establish how the noise affects protein identification, we introduced synthetic noise into the blockade distributions (Supplementary Fig. 16) using the experimentally measured noise power spectral density (PSD) reported in Ref. 37, reproduced in Supplementary Fig. 17. Figure 3d illustrates how a conductance distribution changes as one increases the data collection frequency and, consequently, the noise amplitude. At 10 kHz, the overall histogram shape remains largely preserved, whereas beyond 100 kHz, the noise washes out the essential features of the distribution, transforming it into a Gaussian profile. Importantly, the mean blockade conductance remains unchanged across all noise levels, meaning that the prediction of a protein MW, which depends primarily on the distribution’s mean, remains unaffected by the noise.

We quantified the accuracy of protein identification by determining the nearest (in terms of the EMD) idealized distribution from the *E. coli* conductance dataset to a noisy distribution of an analyte protein. Figure 3e plots the percentage of proteins identified correctly by the EMD calculation from the 3,440 protein dataset as a function of current sampling frequency using the experimentally measured noise PSD.^37^ For a 12 nm pore volume, the EMD method achieved nearly 100% accuracy up to 10 kHz (Fig. 3e). To generalize this result to larger pores, for which specific experimental PSDs are not available, we evaluated the identification accuracy as a function of the total noise amplitude (*σ_G_*). Blockade conductance distributions obtained using smaller pores were found to retain their features better than those obtained using larger pores as the noise amplitude increases (Supplementary Fig. 18). Consequently, larger pores are more susceptible to noise-induced misclassification of proteins under the same noise conditions (Fig. 3f). In practice, using an array of pores of different sizes may considerably increase the identification fidelity as pores slightly larger than the proteins provide the best signal-to-noise characteristics. Similar identification accuracy was obtained when the blockade distributions were smoothed (Supplementary Fig. 19), indicating that our protein identification method is robust to local variations in the histogram height that originate from the finite sampling of the protein orientations. Plotting the maximum tolerable noise amplitude required for 95% identification accuracy for each pore diameter (Fig. 3g) provides design guidelines for practical implementation of our protein identification method.

### Conductance distributions resolve conformational states of a protein

A biological state of a protein is determined by its 3D conformation that changes upon ligand binding or activation via a posttranslational modification. To determine if a conductance distribution measurement can detect such conformational transitions, we curated a set of 24 experimentally resolved apo–holo protein pairs, selected to exhibit clear, biologically meaningful conformational changes upon ligand binding (Supplementary Fig. 20). Computing the blockade currents for each protein in the dataset in 5,000 random orientations reveals that a ligand-induced conformational transition produces a shift in the blockade distributions (Fig. 4a and Supplementary Fig. 21). As shown in representative examples (Fig. 4a), large, hinge-like domain motions result in a significant EMD separation (1DPP–1DPE), whereas more subtle loop rearrangements are also detectable (1N4D–1N4A). Critically, these differences originate from the protein’s global conformation, as ‘ligand-stripped’ holo controls (Fig. 4a and Supplementary Fig. 21, gray histograms) are nearly indistinguishable from the intact holo distributions and the MW difference caused by the addition of the ligands shows no correlation with the EMD score (Supplementary Fig. 22a). Reflecting a systematic change in the protein’s 3D shape, the apo conformations were found to produce deeper (by 2.9% on average) blockades than their holo counterparts, whereas the change in the proteins’ volume, computed from their convex hull, showed a moderate correlation with the EMD separation (Supplementary Fig. 22b).

**Fig. 4:**
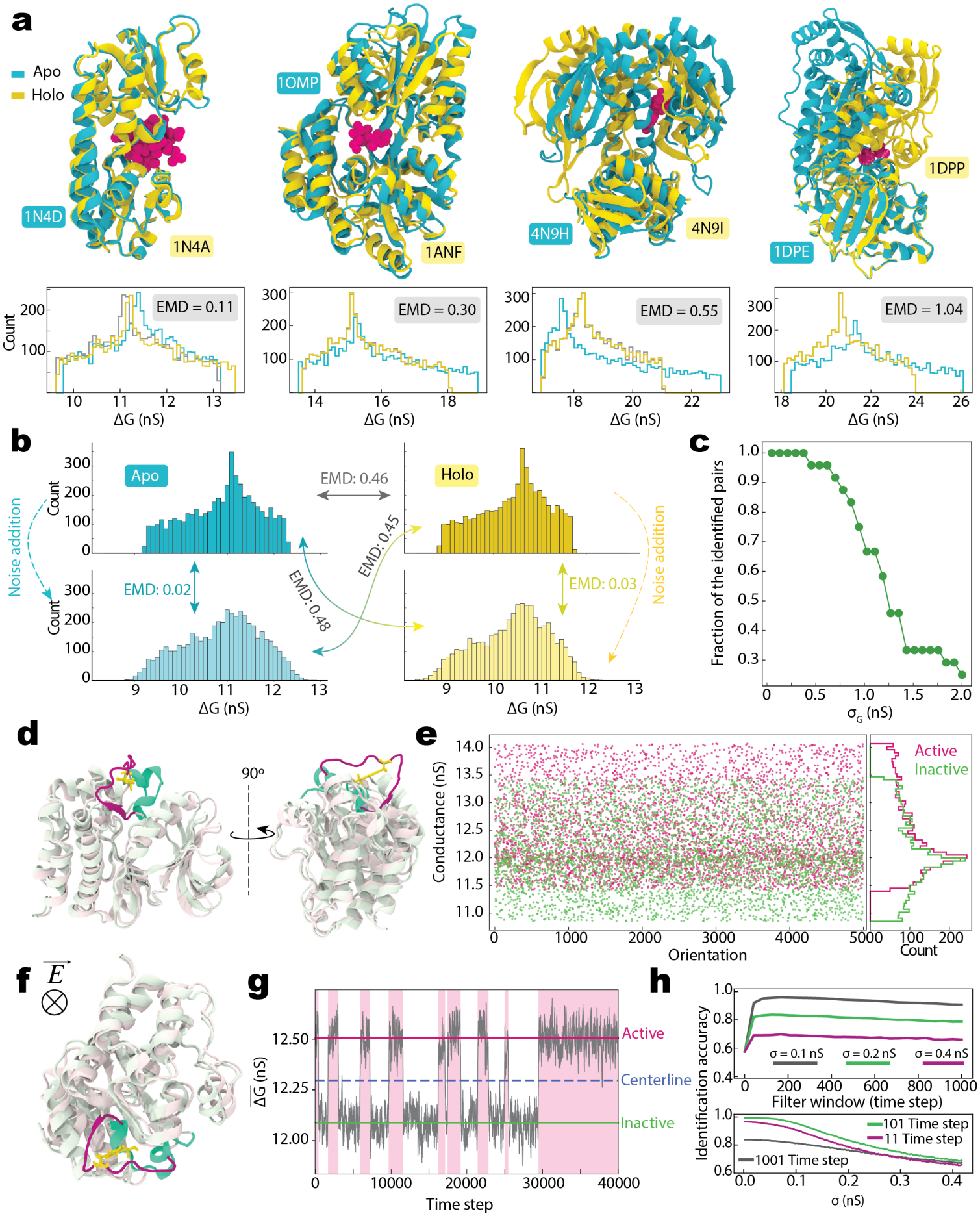
Identification of a protein’s biological state. a, Representative blockade conductance distributions for four apo–holo protein pairs. Apo states are shown in cyan and holo states in yellow, with ligands highlighted in red. Gray histograms show data for the ligand-stripped holo conformations. **b,** Schematic of biological state identification. An apo–holo pair is considered distinguishable when the noisy apo and holo distributions remain closer to their respective noise-free distributions than to each other. **c,** Fraction of correctly identified apo–holo pairs as a function of noise amplitude. **d,** Conformational changes associated with activation of c-Src kinase. The inactive and active structures differ in the conformation of the activation loop (A-loop, red) and C-helix (green), and are regulated by phosphorylation of Y_416_ (yellow). **e,** Blockade conductance distributions for the active and inactive states of c-Src kinase. **f,** Orientation of the c-Src kinase that maximizes the blockade conductance difference between the active and inactive conformations. **g,** Active–inactive state detection for a synthetic trajectory generated by stochastic switching between the two conformations. Shaded backgrounds indicate the underlying conformational state (active, pink; inactive, white). Shown is a 101-time step moving average of the raw conductance trajectory. **h,** Biological state identification accuracy as a function of data filtering window at two noise amplitudes (top) and at three filtering windows and varying noise (bottom). blockade conductance distribution.

To determine the feasibility of detecting such conformational changes in the presence of noise, a given apo–holo pair was considered correctly identified if the following two conditions were met: the noisy apo distribution had a smaller EMD to its true apo reference than to the holo reference, and the noisy holo distribution had a smaller EMD to its true holo reference than to the apo reference (Fig. 4b). Applying this test to the 24 apo–holo pairs, we found the fraction of correctly identified pairs remained above 95% up to *σ_G_* = 0.75 nS, but further increases in the noise amplitude significantly reduced the distinguishability of the conformations (Fig. 4c).

Next, we investigated if a measurement of a blockade conductance distribution can detect a conformational transition caused by a post-translational modification. As a test system, we modeled the activation of c-Src kinase, which is allosterically controlled by the phosphorylation of a key tyrosine residue (Y_416_) that refolds the activation loop (A-loop) and C-helix (Fig. 4d). The blockade conductance distributions for both the active (phosphorylated) and inactive states were found to be clearly distinct and statistically separable (Fig. 4e). The maximum conductance difference occurs when the protein is oriented with its activation loop perpendicular to the electric field, maximizing its contribution to the blocked cross-section (Fig. 4f). Importantly, the difference is not caused by the addition of the phosphate group on the Y_416_ itself, but by the conformational change caused by such an addition: computationally removing the TMP from an active state conformations did not alter the active state’s distribution (Supplementary Fig. 23). Thus, a post-translational modification is not just an asterisk marking a letter of a protein alphabet but a physical factor altering a protein’s function by altering the protein’s shape, a change that is detectable via a measurement of a blockade conductance distribution.

Finally, we investigated conditions for detecting a conformational transition during a time-resolved nanopore conductance measurement. For that, we generated a synthetic trajectory of a single kinase randomly tumbling and stochastically switching between its active and inactive states according to a symmetric reaction-rate Markov model. The instantaneous conductance values were averaged over a pre-determined number of consecutive data points (filter window), similar to raw current trace filtering used in experiments, producing a synthetic current trace (Fig. 4g). Although the spread of the blockade conductance distributions for both active and inactive states is greater than the difference of the two distributions’ mean, stochastic transitions between the two states become visible upon averaging the conformational noise over the filtering window, as long as the filter width remains smaller than the typical time the kinase remains in the same state (Supplementary Fig. 24 and Supplementary Fig. 25).

We quantified state identification using a centerline-based thresholding scheme (see Methods for details). The identification accuracy increases sharply with filter window size for narrow windows (*<* 100 time steps), reflecting effective suppression of high-frequency fluctuations (Fig. 4h, top). Beyond this regime, the accuracy reaches a maximum and then gradually decreases, as excessive averaging obscures discriminative features in the current trace. At low noise levels (*σ* = 0.1 nS), high accuracy (*∼* 0.9) is achieved over an intermediate range of filter width, with only a modest decline at large averaging windows. As the noise amplitude increases, the overall accuracy decreases and becomes less sensitive to the choice of the filter window (Fig. 4h, bottom). The ability to detect conformational transition from a temporal current trace opens the possibility of directly characterizing the biochemical reaction rates at a single-molecule level.^28, 29^

### Cross-proteome generalization and intruder detection

To determine if our models, trained exclusively on a single-organism computationally predicted dataset (AlphaFold *E. coli*), could be applied to unseen, experimental structures, we curated a new benchmark dataset of 660 experimentally resolved proteins from the Research Collaboratory for Structural Bioinformatics (RCSB) Protein Data Bank (PDB) (Fig. 5a). In contrast to the *E. coli* AlphaFold database, the PDB structures originate from a diverse set of organisms, often lack hydrogen atoms and may have unresolved residues, typically in the flexible loops of the structures. Our *E. coli* models’ predictions for the molecular weight (*R*^2^ = 0.96, Fig. 5b) and molecular volume (*R*^2^ = 0.94, Fig. 5d) remains highly precise when applied to the PDB dataset. Most importantly, the radius of gyration model—the most complex and shape-dependent—performs as well as for the original *E. coli* dataset (*R*^2^ = 0.81, Fig. 5c). Furthermore, the classifiers for sphericity (Fig. 5e) and prolateness/oblateness (Fig. 5f) maintain high performance. These results demonstrate that the statistical features learned from the AlphaFold dataset are universal, physical descriptors of protein geometry.

**Fig. 5:**
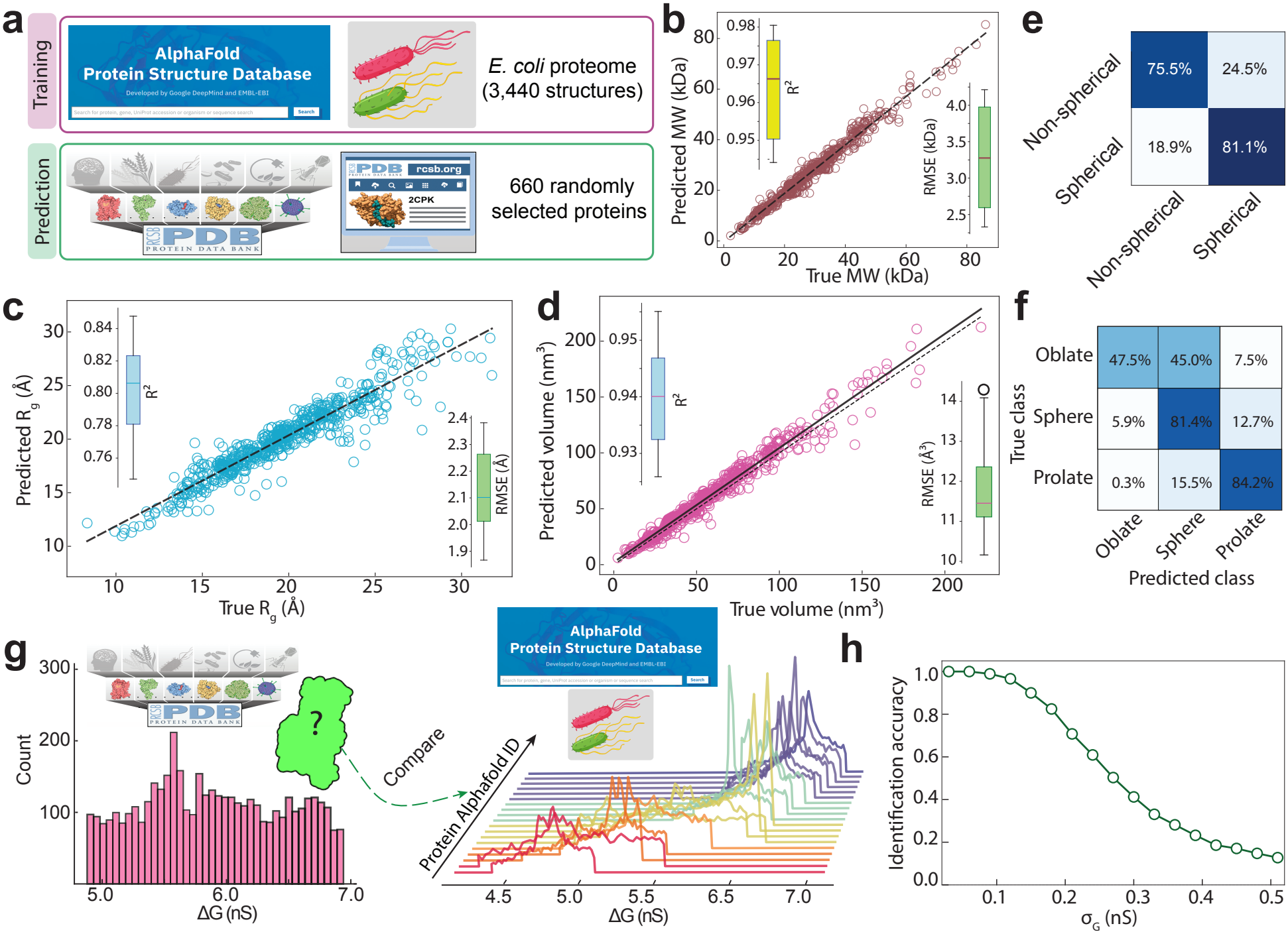
Cross-proteome validation of the conductance distribution models. a, Construction of a benchmark dataset containing 660 experimentally determined protein structures from the RCSB PDB. Models trained exclusively on the *E. coli* AlphaFold dataset were used to predict physical characteristics of these RCSB structures. **b–d,** Model predictions for molecular weight (b), radius of gyration (c), and molecular volume (d) of RCSB proteins using the *E. coli*-trained model. **e, f,** Classification performance for (e) sphericity and (f) prolateness/oblateness, shown as confusion matrices evaluated on the RCSB dataset using the *E. coli*-trained model. All classifications and predictions were performed using a CatBoost model, except for molecular weight, which was predicted using linear regression. **g,** Schematic illustration of the cross-proteome misidentification test. A noisy blockade distribution from an RCSB protein was compared to noise-matched distribution from the *E. coli* reference library. If the closest EMD match in the *E. coli* library is closer than the proteins own noise-free distribution, the RCSB protein is counted as misidentified. **h,** Fraction of RCSB proteins misidentified as a function of added noise amplitude.

We then performed a cross-proteome misidentification test to challenge our *E. coli* reference library (from Fig. 3). This test addressed the following question: is the space of conductance distributions sparse enough that a novel protein will be recognized as ‘new’, or will it be confused with an existing entry? As illustrated in Fig. 5g, we took a noisy distribution from the RCSB protein and compared its EMD to its own noise-free reference and to all 3,440 noise-matched distributions from the *E. coli* library. A misidentification was counted if an *E. coli* protein was a closer match. The fraction of misidentified RCSB proteins remained low (*<* 5%) even under significant noise (*σ_G_ <* 0.15 nS) (Fig. 5h). This result provides strong evidence that a computationally-generated blockade conductance library offers a robust, generalizable framework for species-agnostic protein identification.

## Conclusions

We have shown that distributions of nanopore blockade conductance can be used to identify individual folded proteins from a library of thousands, resolve sub-nanometer conformational states, and mark unseen molecules as intruders. The advent of reliable structure prediction tools permits computational prediction of the conductance signatures for a vast number of proteins and makes our protein identification method applicable to a wide range of protein species across the majority of biological organisms. Practical implementation of our protein identification approach will require methods to trap individual proteins within nanopores for extended periods of time. Such methods may involve solid-state nanopores coated with either lipid^30^ or polymer^31^ films, electro-osmotic nanopore traps,^24, 37^ or wide biological nanopores^32–34^ functionalized for reversible attachment of proteins to the nanopore walls. A proteome-scale analysis will require an array of pores of different cross sections to pre-sort proteins according to their size and provide the best contrast in the ionic current distributions for distinguishing similar size proteins. Although the physical interactions that enable protein trapping may influence the rotational states explored by the trapped proteins, such an orientational bias can be accounted for in the calculations of the blockade current distributions. Yet another possibility is to use graphite nanoslit channels^44^ which have been shown to possess atomically precise dimensions, smooth surfaces, and lengths spanning tens of microns, potentially making it feasible to record an ionic current distribution from a freely translocating molecule.^45^

## Acknowledgements

We thank Dr. James Wilson and Dr. Wei Si for their participation in the early stages of the project and Dr. Christopher Maffeo for his assistance with parallelizing the SEM code and optimizing its performance.

## Authors contributions

Conceptualization: AA

Methodology: BM, KS, AA

Investigation: BM, KS, AA

Visualization: BM

Funding acquisition: AA

Project administration: AA

Supervision: AA

Writing – original draft: BM, AA

Writing – review & editing: AA, BM, KS

## Methods

### Calculations of blockade current distributions

The predicted all-atom structures of 4,370 proteins from the *Escherichia coli* proteome^38^ were downloaded from the AlphaFold database (F1-model v4). Using VMD^46^ and its orient module, each protein was centered at the origin, with its longest principal axis aligned along the Cartesian *z*-axis, and the remaining two aligned to the *x* and *y* axes. Proteins extending more than 115 Å along the *z*-axis were excluded from the ionic current analysis. Next, we removed from the analysis structures for which the average predicted local distance difference test (pLDDT) score returned a value of less than 80%. After removing large or poorly predicted structures, the resulting dataset contained 3,440 unique proteins. Ionic current calculations were then performed using the Steric Exclusion Model (SEM),^35^ with modifications to automate the input file generation. Each aligned protein was positioned at the center of a cubic box (120 Å on side), and the 3D conductivity map was generated using 16.6 S/m for bulk electrolyte conductivity, which corresponds to the simulated conductivity of 1 M KCl.^35^ To capture how the blockade current varies with the protein orientation, 5,000 random rotations were generated uniformly in 3D space using the scipy.spatial.transform.Rotation module. For each orientation, the SEM algorithm computed the total ionic current flowing through the cubic box along the *z*-axis, which was then normalized by the applied voltage of 1 V to obtain the conductance. The open-pore conductance was determined by computing the current through an empty 120 Å-side cube under identical conditions. For each protein, the 5,000 conductance values were subtracted from the open-pore conductance to produce the conductance distribution of the protein. Wherever smoothing of the distribution is mentioned, it was performed by applying a moving average to the histogram bars using five neighboring bins (two to the left and two to the right), while the first two and last two bins were left unchanged.

### Calculations of protein volume, sphericity, and prolateness

The overall shape of each protein was quantified using the following three geometric descriptors: the enclosed volume, the sphericity index, and the prolateness parameter. For each protein structure, the Cartesian coordinates of all atoms were used to construct a convex hull with the ConvexHull class from the scipy.spatial library in Python. The convex hull provided a minimal bounding polyhedron that fully encloses the protein, from which the total enclosed volume (*V*) and the surface area (*A*) of the polyhedral hull were computed. The sphericity index (Ψ) was then calculated according to the standard geometric definition:

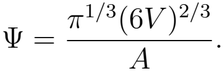

For a perfect sphere, Ψ = 1. Larger deviations from unity indicate increasingly elongated or flattened shapes.

The global shape anisotropy of each structure was quantified using the mass-weighted gyration tensor, defined as

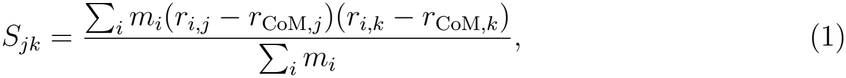

where *m_i_* and **r***_i_* are the mass and Cartesian coordinates of atom *i*, respectively, and *j, k ∈ {x, y, z}*. Diagonalization of **S** yields eigenvalues *λ_a_ ≥ λ_b_ ≥ λ_c_*, corresponding to the squared principal radii of gyration *a*^2^, *b*^2^, and *c*^2^. The normalized prolateness parameter *P* was computed as

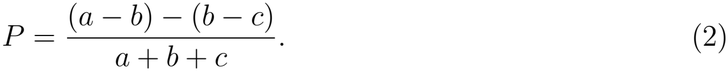

Positive / negative *P* values indicate prolate (elongated) / oblate (flattened) shapes, whereas values near zero (*|P | <* 0.05) correspond to nearly spherical objects.

### Machine learning analyses

To assess the relationship between the average blockade conductance (Δ̅*G̅*) and molecular weight, we trained a simple linear regression model.^39^ For each protein feature, the dataset was randomly partitioned into training (80%) and testing (20%) subsets across multiple random seeds. Model performance was evaluated on the test sets using the coefficient of determination (*R*^2^) and the root mean squared error (RMSE). This procedure was repeated for each replicate and feature to ensure robustness.

To predict the radius of gyration (*R_g_*) and molecular volume, we used the CatBoost algorithm.^40^ The input features comprised six statistical descriptors of the blockade signal: mean, standard deviation, skewness, kurtosis, coefficient of variation, and entropy. This six-dimensional feature vector served as the input to the CatBoost model, with *R_g_* (and, separately, volume) as the target variable. Model performance (*R*^2^ and RMSE) was again computed over 25 iterations of random train–test splits. All analyses were implemented in Python using the scikit-learn and catboost libraries.

To identify an unknown blockade histogram from the database, we applied a distance-based matching strategy. Each histogram was represented by its binned probability distribution and its similarity to the query histogram was quantified using earth mover’s distance.^41^ For an unknown histogram *H*_unknown_, the distance to each reference histogram *H_i_* in the database was computed as

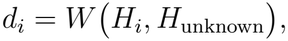

where the index *i* iterates over the reference histograms in the database, *d_i_* is the corresponding distance score, and *W* (*·*) denotes the Wasserstein distance operator. The set of distances *{d_i_}* was then used to rank candidates, with smaller values indicating greater similarity. To identify a protein from the dataset, we compute the pairwise EMD distance between the unknown histogram and all reference histograms in the database. The reference with the smallest distance is selected as the predicted identity. In the absence of noise, identical histograms should yield a distance of zero, corresponding to exact matches. For noisy distributions, the EMD distances are nonzero and the protein is assigned the identity of the reference entry with the minimum EMD (the closest match). The prediction is then compared to the ground-truth label of the unknown sample. If the predicted and ground-truth labels coincide, the identification is considered correct; otherwise, it is marked as a misidentification.

### Noise addition to blockade traces

Stochastic noise was added to each protein blockade distribution to simulate variability of experimental measurement caused by noise. Each protein’s current distribution contained 5,000 conductance values. For each protein, a noise vector of equal length was drawn from a Gaussian distribution with zero mean and standard deviation *σ_G_*, matching the target amplitude of experimental noise at a specific acquisition frequency. The noisy distribution was generated by adding this vector elementwise to the original conductance vector. This procedure was applied independently to each protein. Histograms of noisy blockade distributions were then computed from the 5,000 conductance values using 50 bins.

### All-atom models of spheroids

To systematically investigate the effect of particle shape on nanopore conductance, we constructed a series of all-atom spheroids derived from a 15*×*15*×*15 nm^3^ graphene slab generated using the CHARMM-GUI Nanomaterial Builder plugin.^47^ Atoms within the spheroidal volume defined as (*x/a*)^2^ + (*y/b*)^2^ + (*z/c*)^2^ *<* 1 were retained to form individual particles. Five representative aspect ratios were chosen to span a broad range of shapes, from spherical to oblate and prolate geometries with semi-axis ratios (*a*: *b*: *c*) of (12:12:12), (24:24:5), (24:24:12), (5:5:24), and (12:12:24). To enable direct comparison of the blockade current distributions across different shapes, the spheroids’ dimensions were uniformly scaled so that all shapes had the same volume, a volume of a 21 Å radius sphere. The resulting atomic coordinates were exported as individual PDB files for subsequent conductance distribution calculations.

### Atomic models of apo–holo structure pairs

Apo–holo protein pairs exhibiting conformational differences were identified through a targeted search of the RCSB PDB. The search was limited to structures of single-chain soluble domains that fit within a volume of 12 *×* 12 *×* 12 nm^3^. Pairs were selected such that the holo structure contained a resolved ligand (absent in the corresponding apo structure) and the structural annotations indicated the presence of a global conformational change. In total, we curated a set of 24 protein pairs, including ligand-binding domains, hinge-mediated systems, and kinase families.

For each selected pair, missing atoms were added using the psfgen plugin of VMD.^46^ Residues missing in either apo or holo structures were removed from the other structure of the apo–holo pair to ensure that only the residues common to both structures were retained in the final models. Doing so eliminated a possible MW bias associated with incomplete experimental structures and in practice required removal of less than 5% of the residues. The resulting apo and holo structures were aligned using TM–align^48^ to ensure that each rotation corresponds to the same protein orientation, enabling direct comparison of the conductance values.

### Simulations of conformation transitions in human c-Src kinase

All-atom coordinates of the human c-Src kinase in its inactive, phosphorylated active, and unphosphorylated active conformations were obtained from the PDB, entries 2SRC,^49^ 1YI6 (unpublished), and 1Y57,^50^ respectively. Only the catalytic domain (residues W_260_ – T_521_) of the protein was retained from these three structures to ensure a consistent comparison of the conformations. Phosphorylation of T_416_ in the active structure (1YI6) was introduced using the TP1 patch of the CHARMM36 force field. Missing hydrogen atoms were added using the psfgen plugin of VMD. The resulting structures were inspected to verify correct bonding, protonation states, and patch application. The systems were then energy-minimized to remove steric clashes prior to random-rotation and SEM analysis workflows.

Switching between the active and inactive protein conformations was modeled as a symmetric two-state Markov process with a single transition rate. A time series of blockade conductance was first generated independently for the active and inactive states using 20,000 random orientations, denoted as series *a* and *b*, respectively. A synthetic trajectory was then constructed by stochastically interleaving samples from these two time series according to a continuous-time Markov switching model discretized at the sampling interval Δ*t*. At each time step, the protein can be in either its active (*s* = 0) or inactive (*s* = 1) state. Transitions between the states are governed by a switching rate *k*, which is assumed to be identical for both transition directions (active ⇌ inactive). The probability of switching a state during a single time step is then *p*_switch_ = 1 *− e^−k^* ^Δ^*^t^.* At each step, a random number is drawn from a uniform distribution on [0, 1). If this number is smaller than *p*_switch_, the system transitions to the opposite state, otherwise it remains in the current state.

To identify the state associated with each conductance value in a synthetic trajectory, we first defined two reference blockade levels corresponding to the active and inactive states, taken as the mean conductances of their respective blockade distributions, namely *µ*_active_ and *µ*_inactive_. Synthetic trajectories were then subjected to additive Gaussian noise with zero mean and standard deviation *σ*, representing measurement noise, which was introduced after temporal filtering of the signal. Identification was performed relative to a central decision boundary defined as the midpoint between these two means, *c* = (*µ*_active_ + *µ*_inactive_)*/*2. Each measurement was assigned to the active state if its conductance exceeded *c*, and to the inactive state otherwise. The predicted sequence of states was compared to the ground-truth labels (shaded background in Fig. 4g), and the overall identification accuracy was defined as the fraction of correctly classified points over the entire trajectory.

### Estimates of the minimal trapping time

The minimal time required to measure the nanopore conductance distribution of a protein was determined by considering both the time required for the protein to sample its rotational degrees of freedom by diffusion (Supplementary Fig. 3a) and the shot noise of an ionic current recording (Supplementary Fig. 3c). For these estimates, we randomly selected 100 proteins from the *E. coli* dataset. We estimated the time required for a protein to complete a full 360*^◦^* reorientation by treating it as a one-dimensional rotational diffusion process. The characteristic rotational timescale was calculated as 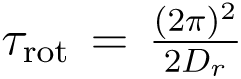 where the rotational diffusion coefficient *D_r_* varied from 6.5*×*10^6^ to 1.3*×*10^8^ rad^2^/s for our 100 protein samples. The rotational diffusion coefficients were estimated using HYDROPRO 11.^51^

The minimum acquisition time required to reduce the uncertainty imposed by shot noise in an ionic current blockade measurement to below 1% was estimated from the counting statistics of the ion transport. For an ionic current *I*, the flux of ions through the nanopore is *I/*(*z e*), where *e* is the elementary charge and *z* is the ionic valence (assumed *z* = 1). Because the relative shot-noise uncertainty scales as 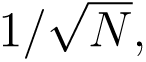 achieving a precision better than 1% requires detecting at least *N* = (1*/*0.01)^2^ = 10^4^ ions. The ionic current was estimated from the blockade conductance using *I* = *G V*, assuming an applied transmembrane bias *V* = 0.1 V. The relevant quantity for the assessment of the effect of noise was chosen to be the bin width that a blockade conductance distribution is divided into when constructing the histogram from instantaneous conductance values: *I*_bin_ = Δ*G*_width_*V/*50, where Δ*G*_width_ is the width of the blockade conductance distribution and the factor 50 is the number of bins (Supplementary Fig. 3b). The minimum acquisition time per bin was thus obtained as Δ*t*_bin_ = *N z e/I*_bin_, where *N* = 10^4^ ions corresponds to the requirement for 1% shot-noise uncertainty. The total acquisition time for the full distribution, consisting of 50 histogram bins, is Δ*t* = 50 Δ*t*_bin_.

## Data availability

All datasets generated in this study are provided in the .h5 format.^52^ The primary dataset corresponds to the *E. coli* proteome modeled using AlphaFold and includes, for each protein, the AlphaFold identifier, blockade conductance distributions for nanopores with diameters of 12, 15, 18, 20, and 24 nm, molecular weight, molecular volume, radius of gyration (*R*_g_), prolateness, and sphericity index. A complementary dataset derived from 660 experimentally resolved protein structures obtained from the RCSB PDB is also available. For this set, blockade conductance traces were computed for the 12 nm nanopore, and the same structural descriptors (molecular weight, volume, *R*_g_, prolateness, sphericity index) were stored using the same .h5 format. The curated apo–holo dataset is provided in the same file format and contains, for each matched pair, the apo and holo PDB identifiers, blockade conductance distributions, molecular weight, *R*_g_, and molecular volume for both states, along with the backbone RMSD between the apo and holo structures.

