## Supplementary Information for "Identification of folded proteins via nanopore measurement of their shape"

E-mail: aksiment@illinois.edu

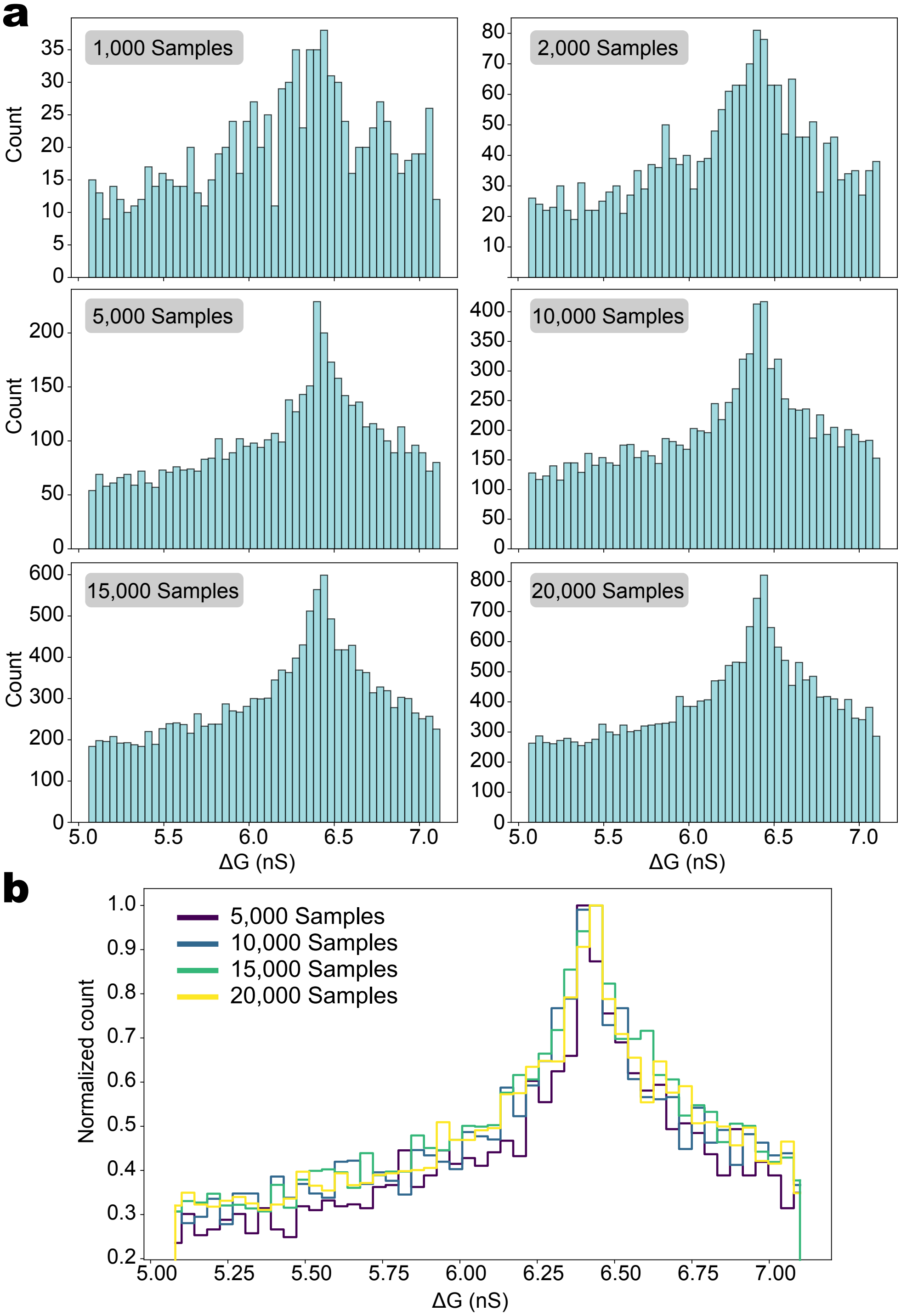


**Supplementary Fig. 1: Effect of sampling on protein conductance histogram.** **a,** Distribution of conductance blockade values ($\Delta G$) for the specified numbers of unique protein orientations. All histograms were constructed to have 50 bins using the CPH4 synthase (AF-P65870). **b,** Same as in panel a, but showing the normalized histograms of the conductance blockade. The normalization was performed by dividing each histogram by the total number of samples. Data for 1,000 and 2,000 orientations are not shown.

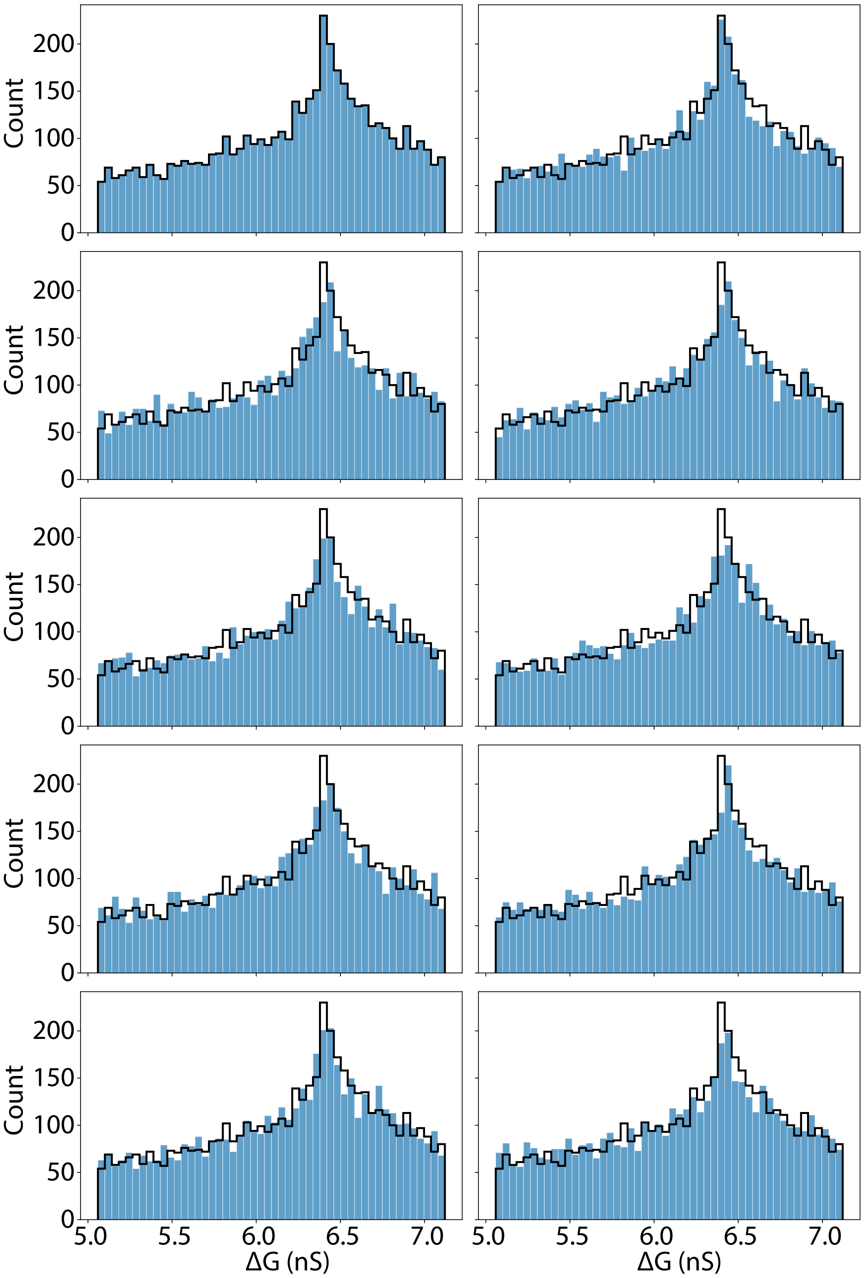


**Supplementary Fig. 2: Conductance blockade histograms of the same protein obtained using different sets of random orientations.** Shown are blockade conductance distributions of CPH4 synthase (AF-P65870) each obtained using a unique set of 5,000 random orientations. The black outline shows the conductance distribution from the top-left panel.

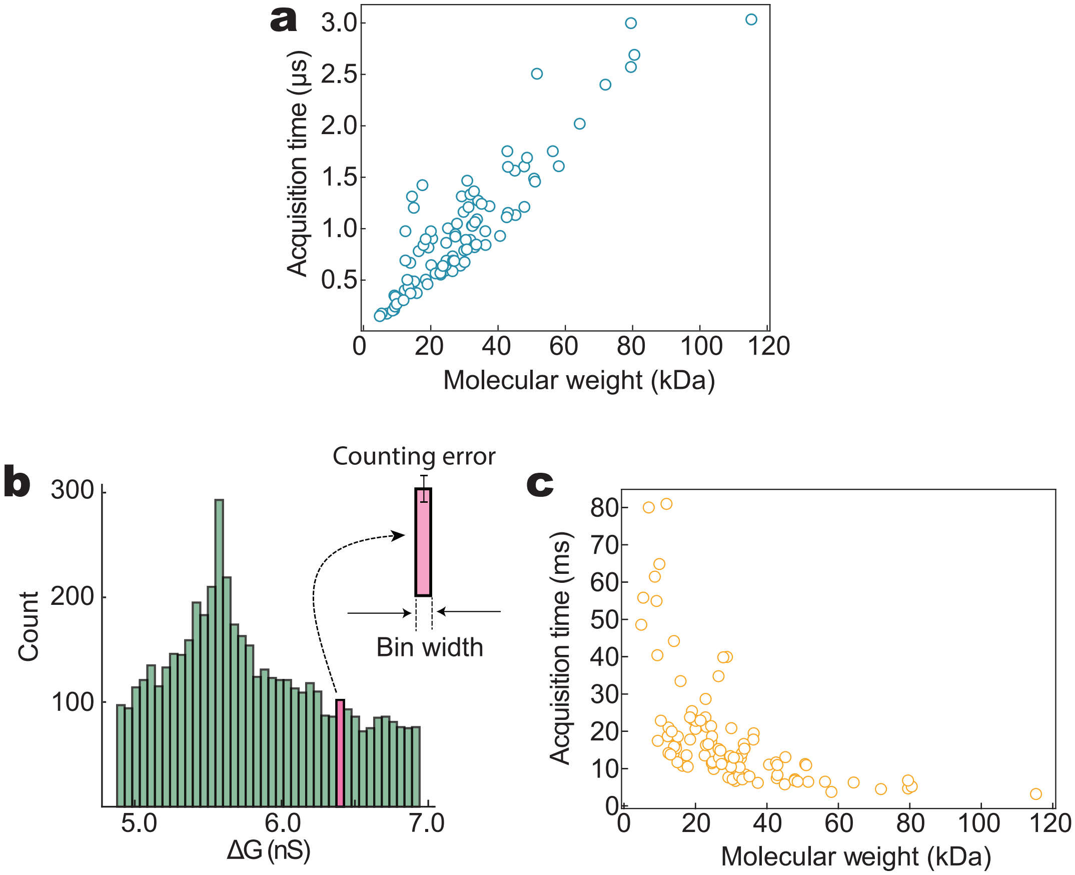


**Supplementary Fig. 3: Acquisition time required to resolve protein blockade signals.** **a,** Estimated acquisition time required to sample a full $360^\circ$ rotational reorientation of a protein, modeled as one-dimensional rotational diffusion. The characteristic rotational timescale is calculated from the rotational diffusion coefficient $D_r$ using $\tau_{\text{rot}} = (2\pi)^2/(2D_r)$, for proteins spanning $D_r = 6.5 \times 10^6$ to $1.3 \times 10^8$ $\text{rad}^2/\text{s}$. Rotational diffusion coefficients were estimated using HYDROPRO 11.[15] **b,** Schematic illustrating the acquisition time estimations from counting statistics of the blockade distribution. The distribution is discretized into 50 bins. For each bin, the acquisition time required to achieve a 1% relative counting error is calculated assuming shot noise-limited statistics. The total acquisition time is then obtained by multiplying the per-bin acquisition time by the number of bins (50). **c,** Estimated minimum acquisition time required to reduce shot noise uncertainty in ionic current blockade measurements below 1% for 100 randomly selected proteins from the *E. coli* dataset. The noise level is estimated from the bin width of the blockade conductance distribution. The calculations were done assuming an external transmembrane bias of 0.1 V.

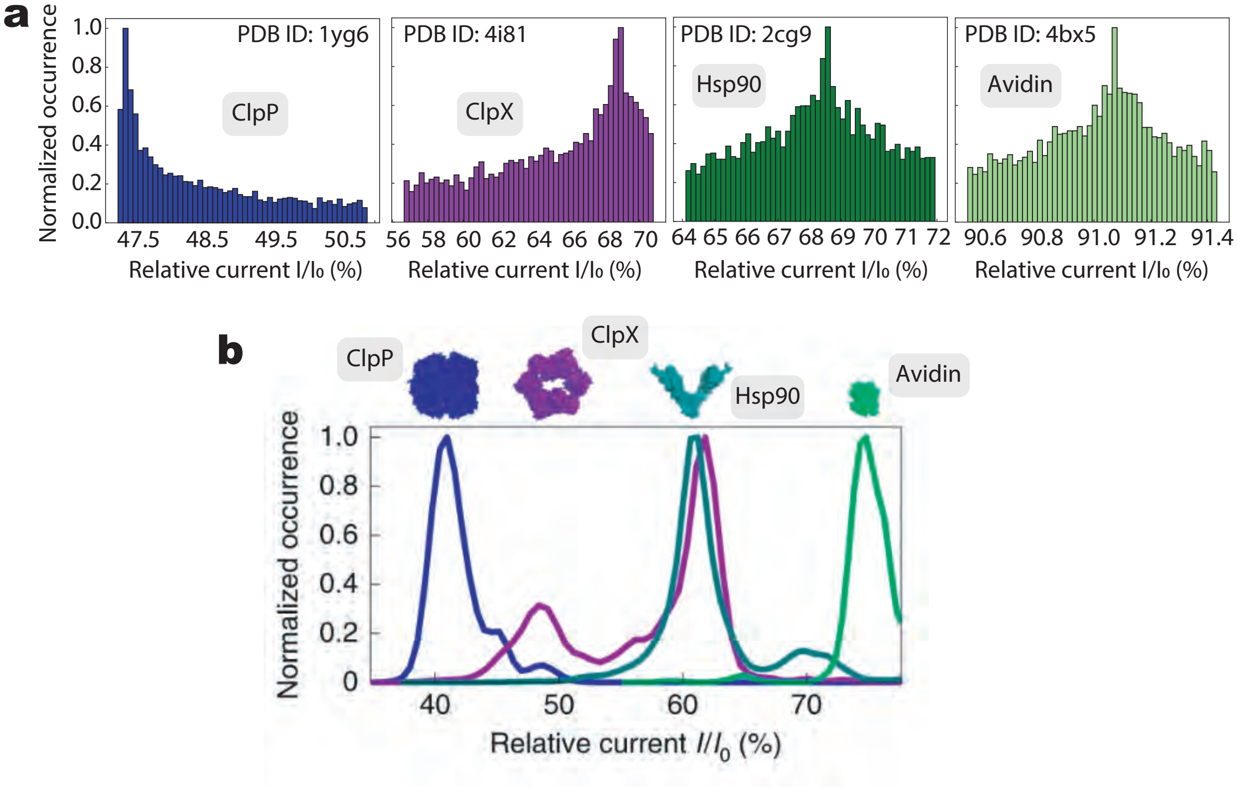


**Supplementary Fig. 4: Relative current of proteins characterized by NEOtrap experiments.** **a,** Relative current distribution calculated using SEM. Each distribution was constructed by placing a protein inside an 11 nm diameter cylindrical pore in 5,000 random orientations. **b,** Experimentally measured relative current histogram for the four trapped proteins: ClpP (blue), ClpX (purple), Hsp90 (green), and avidin (cyan). Experimental data adapted from Ref. 1.

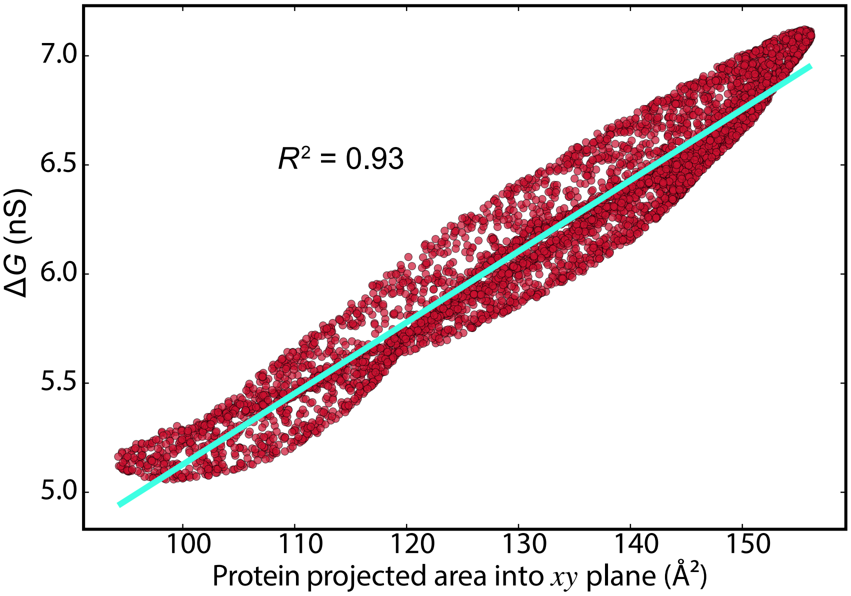


**Supplementary Fig. 5: Blockade conductance versus projected cross-section area of a protein blocking the current.** Each data point represents one of 5,000 unique orientations of CPH4 synthase (AF-P65870) within a 12-nm solvent cube. The cross-section area was computed as a convex hull of the protein's atomic coordinates projected onto the plane normal to the direction of the applied electric field. The cyan line indicates a linear fit to the data.

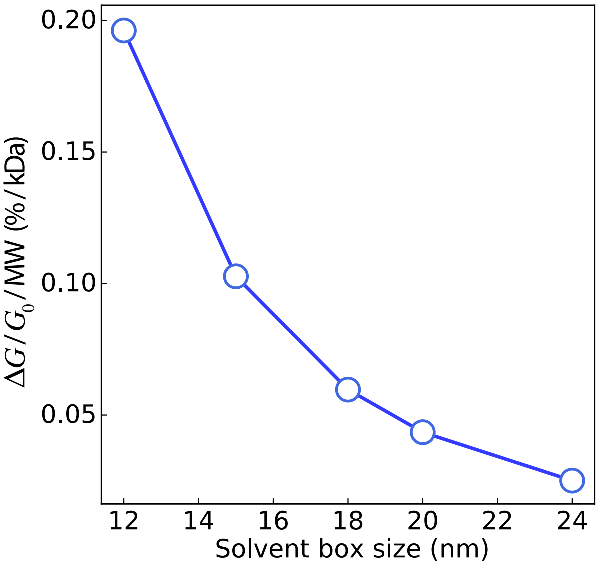


**Supplementary Fig. 6: Pore size dependence of blockade conductance–molecular weight dependence.** Each data point shows the slope of a linear fit of the normalized mean blockade conductance ($\Delta G/G_0$) versus molecular weight dependence (such as the one shown in Fig. 1e) computed for 3,440 proteins and the specified linear dimension of the nanopore volume. Error bars are smaller than the symbols.

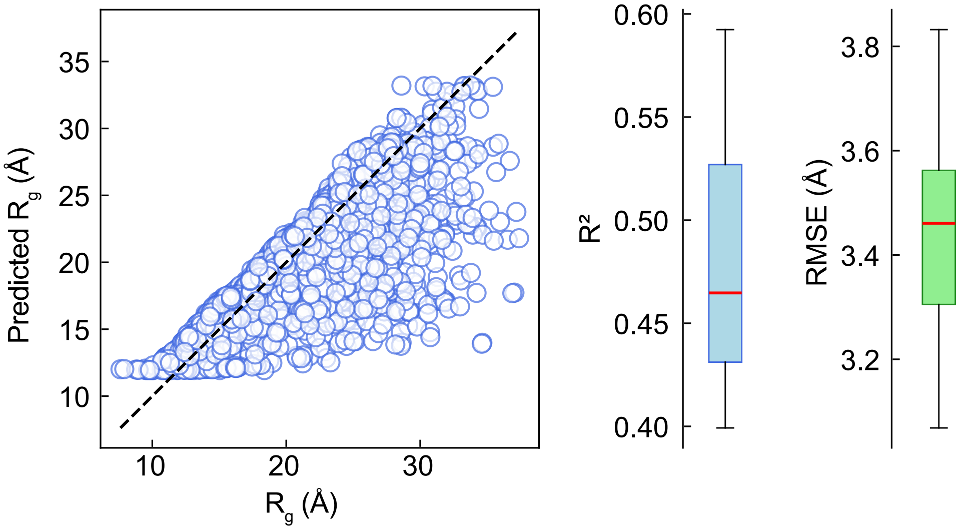


**Supplementary Fig. 7: Prediction of a protein's radius of gyration based on the average blockade conductance.** Radius of gyration for randomly selected 20% of the 3,440 proteins predicted using a linear regression model[2] trained on the remaining 80% of the data. The prediction was based solely on the average conductance blockade. Root mean squared error (RMSE) and the $R^2$ values were computed over 25 random train/test splits, unless specified otherwise.

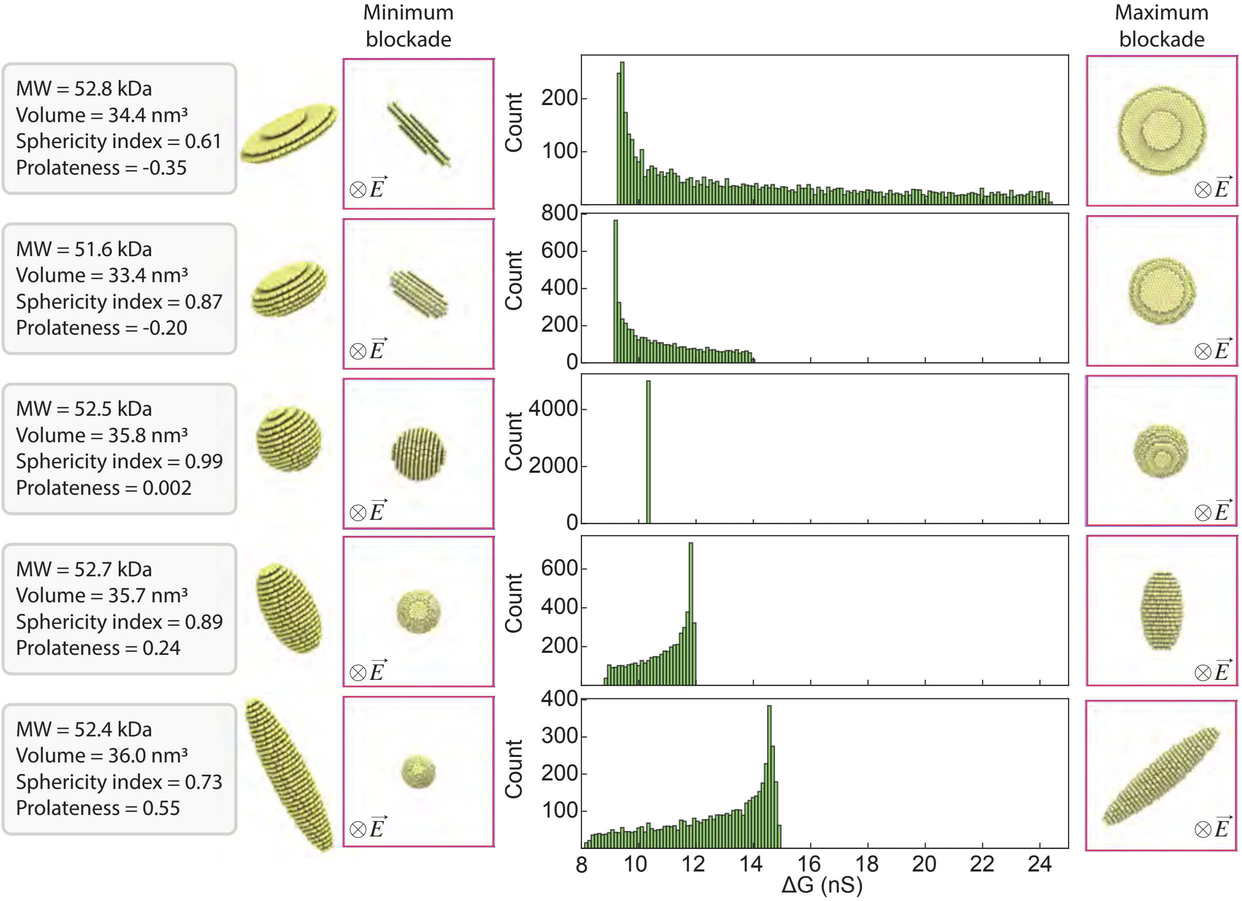


**Supplementary Fig. 8: Blockade conductance distribution of five model spheroids.** The spheroids were carved from a graphite slab to have the same volume and the specified sphericity and prolateness. Each histogram was obtained by computing the blockade current for 5,000 unique orientations of each object at the center of a 12 nm solvent cube.

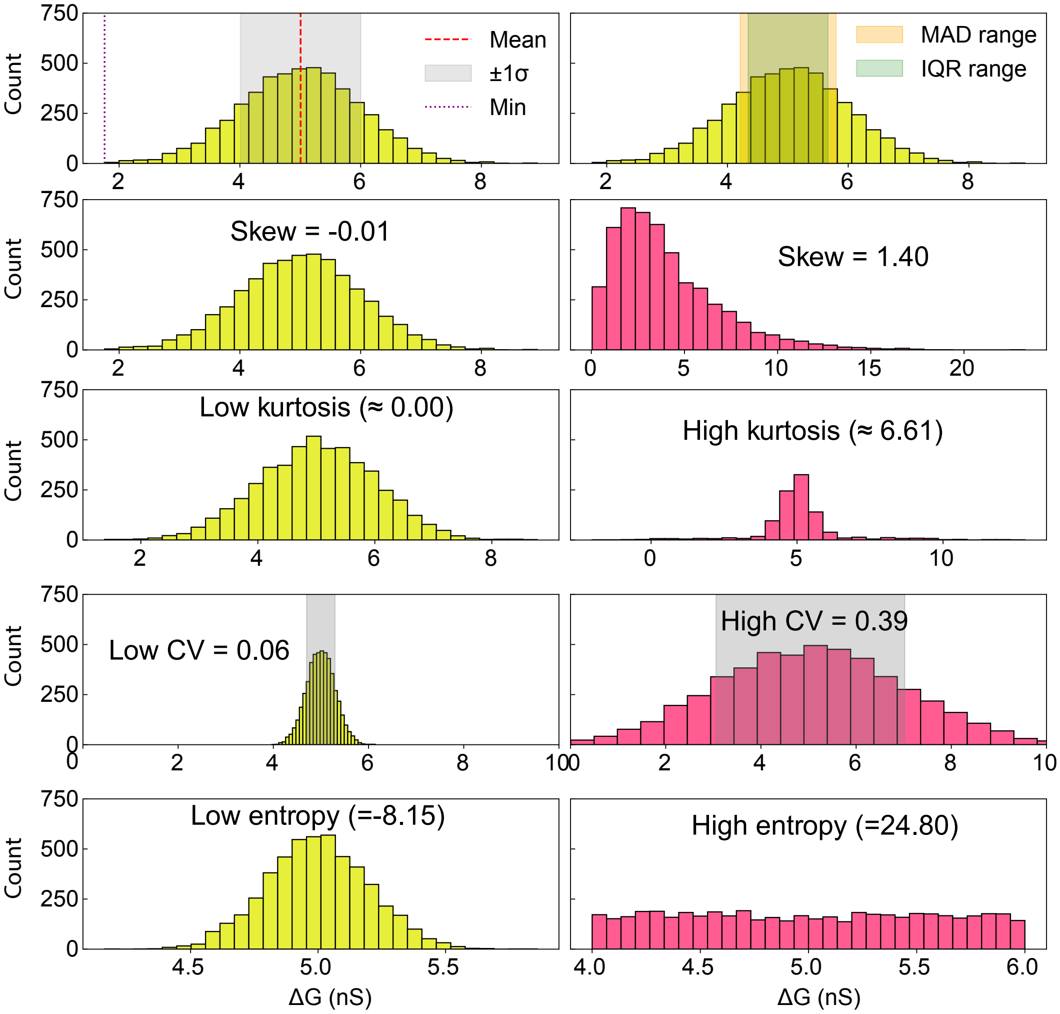



**Supplementary Fig. 9: Statistical features characterizing conductance blockade distribution.** The first row summarizes the key descriptive statistics (mean, standard deviation, and minimum) along with the variability measures (median absolute deviation, MAD; and interquartile range, IQR). Rows 2–5 provide examples of two histograms to illustrate the differences in the skewness (normal versus right-skewed), kurtosis (light versus heavy tails), coefficient of variation (low versus high relative spread), and Shannon entropy (low versus high distribution randomness).

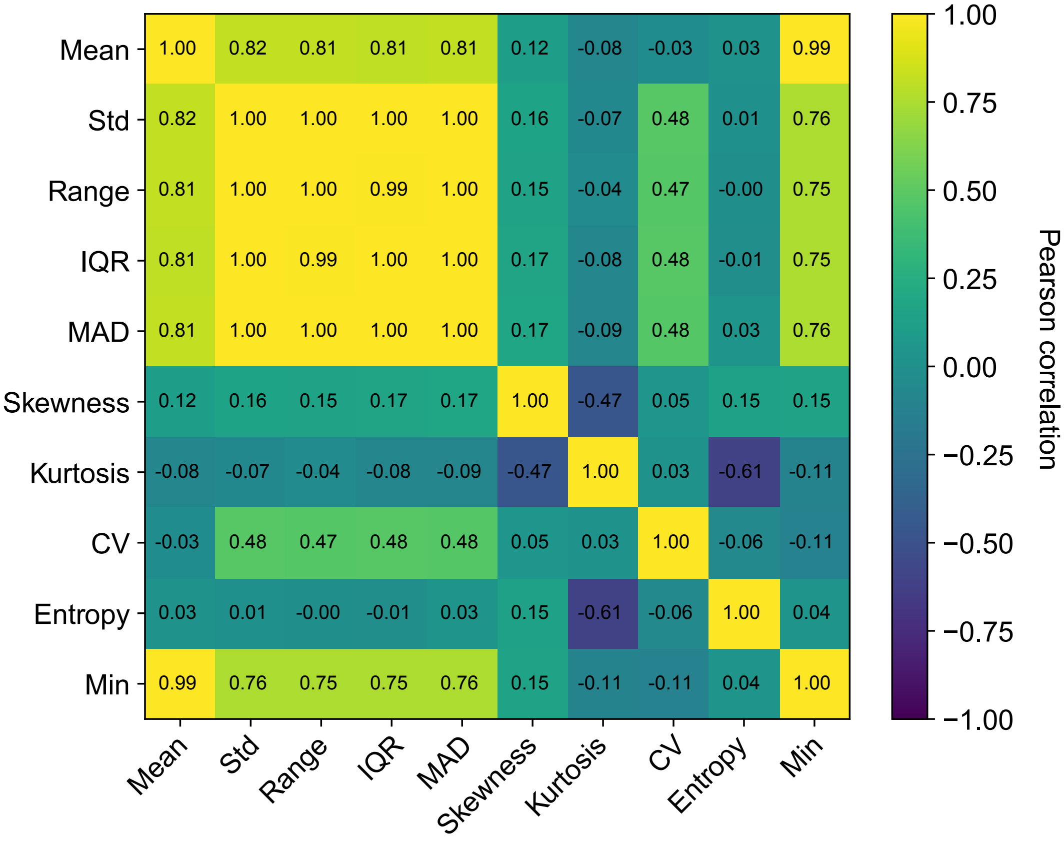



**Supplementary Fig. 10: Pearson correlation matrix for ten statistical features of conductance blockade distributions.** The pairwise Pearson correlation was computed among the ten statistical features shown in Supplementary Fig. 9, using data from 3,440 proteins. Color intensity indicates the strength and direction of correlation (from $-1$ to $+1$).

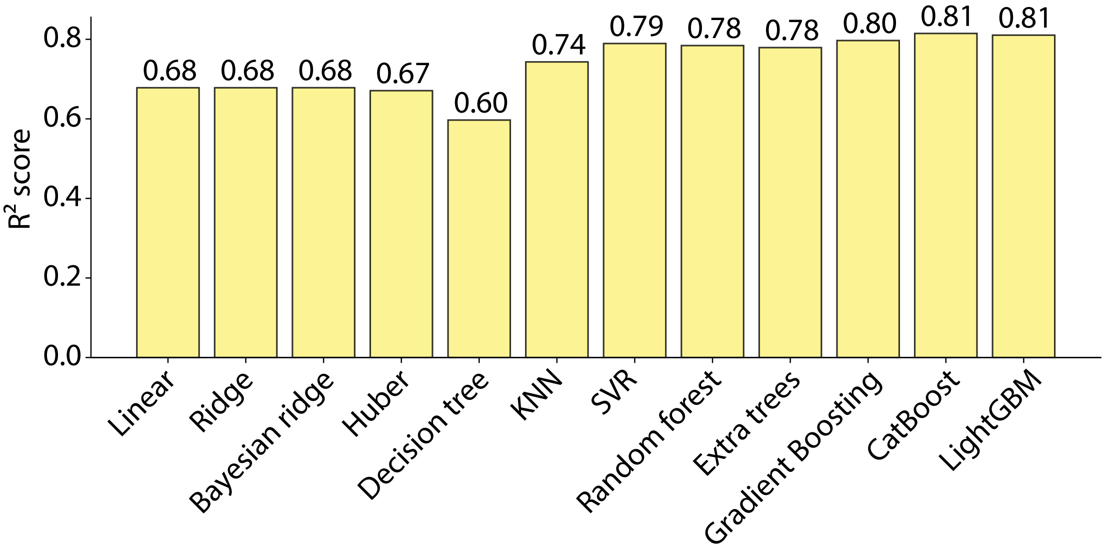


**Supplementary Fig. 11: Performance of regression models for predicting a protein's radius of gyration.** Mean $R^2$ values for the twelve regression algorithms were evaluated over 25 random train/test splits. The radius of gyration was predicted using the following six statistical features of the conductance blockade distributions: mean, standard deviation, skewness, kurtosis, coefficient of variation (CV), and Shannon entropy. The algorithms are linear regression,[2] ridge regression,[3] Bayesian ridge,[4] Huber regression,[5] decision tree,[6] KNN,[7] SVR,[8] random forest,[9] extra trees,[10] gradient boosting,[11] CatBoost,[12] and LightGBM.[13]

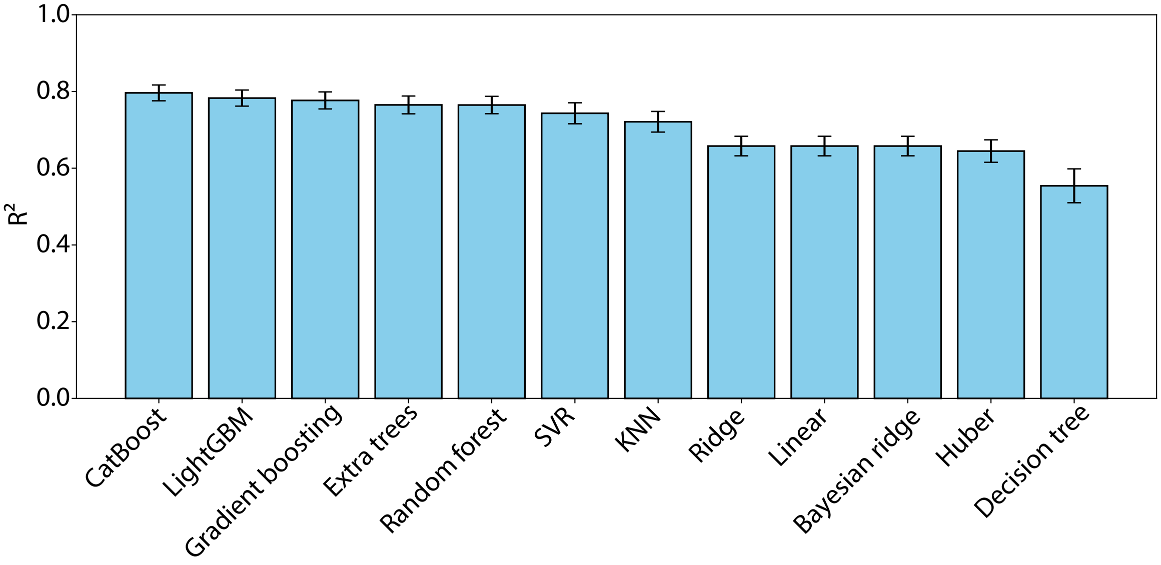


**Supplementary Fig. 12: Prediction of protein sphericity from nanopore conductance distributions.** Classification accuracy for predicting a protein's sphericity using eight machine learning models. Each model was trained on 80% of the dataset and tested on the remaining 20%, repeated 25 times to calculate mean accuracy.

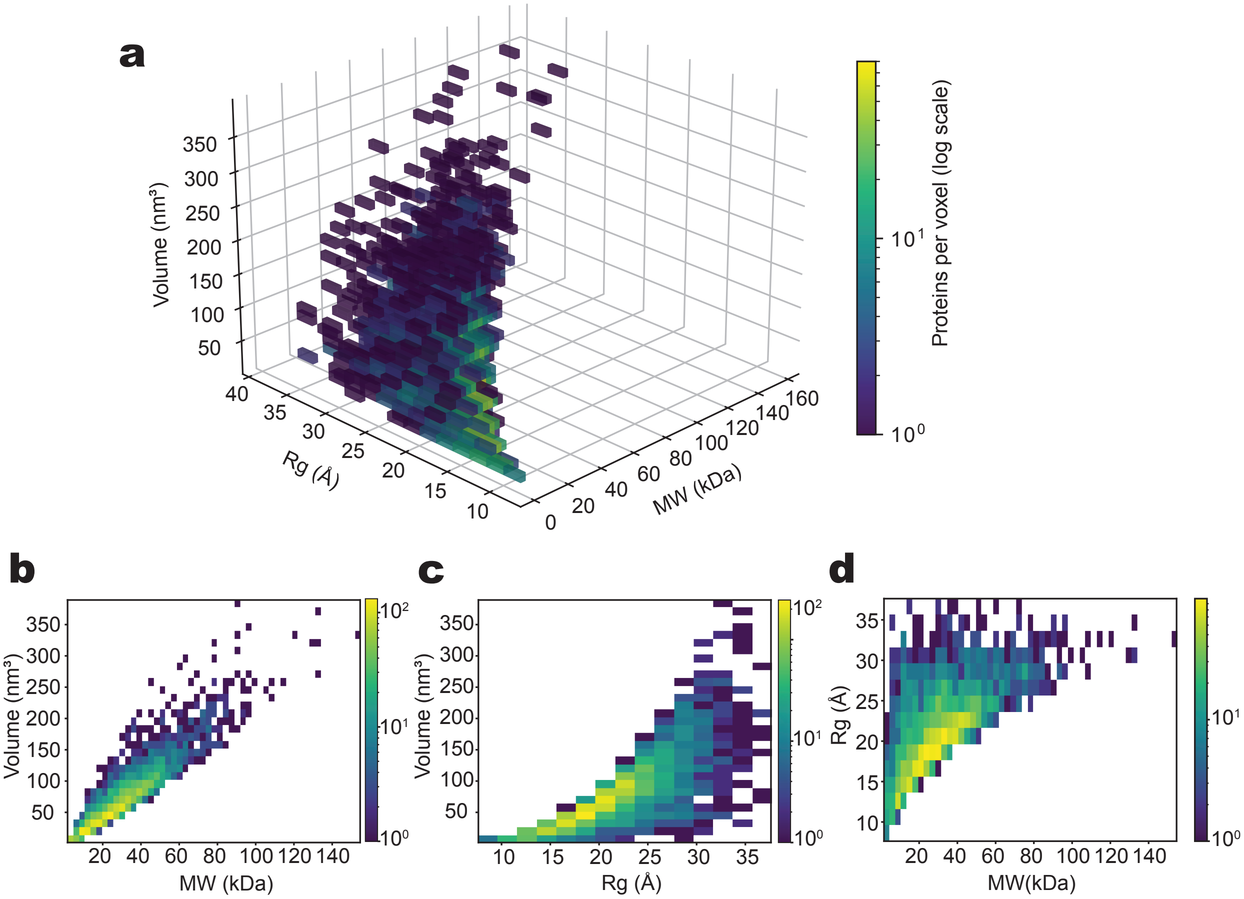



**Supplementary Fig. 13: 3D population density of 3,440 proteins according to their mass, radius of gyration (Rg), and volume space, along with the 2D projections.** **a,** 3D voxel plot showing the distribution of 3,440 proteins. Voxel color intensity (logarithmic scale) corresponds to the number of proteins per voxel. **b-d,** 2D heatmaps showing projections of the 3D plot onto the mass–volume (**b**), Rg–volume (**c**), and mass–Rg (**d**) planes, highlighting protein distribution in each pairwise feature space. Voxels with low occupancy indicate sparsely populated regions where proteins are more likely to be uniquely identifiable.

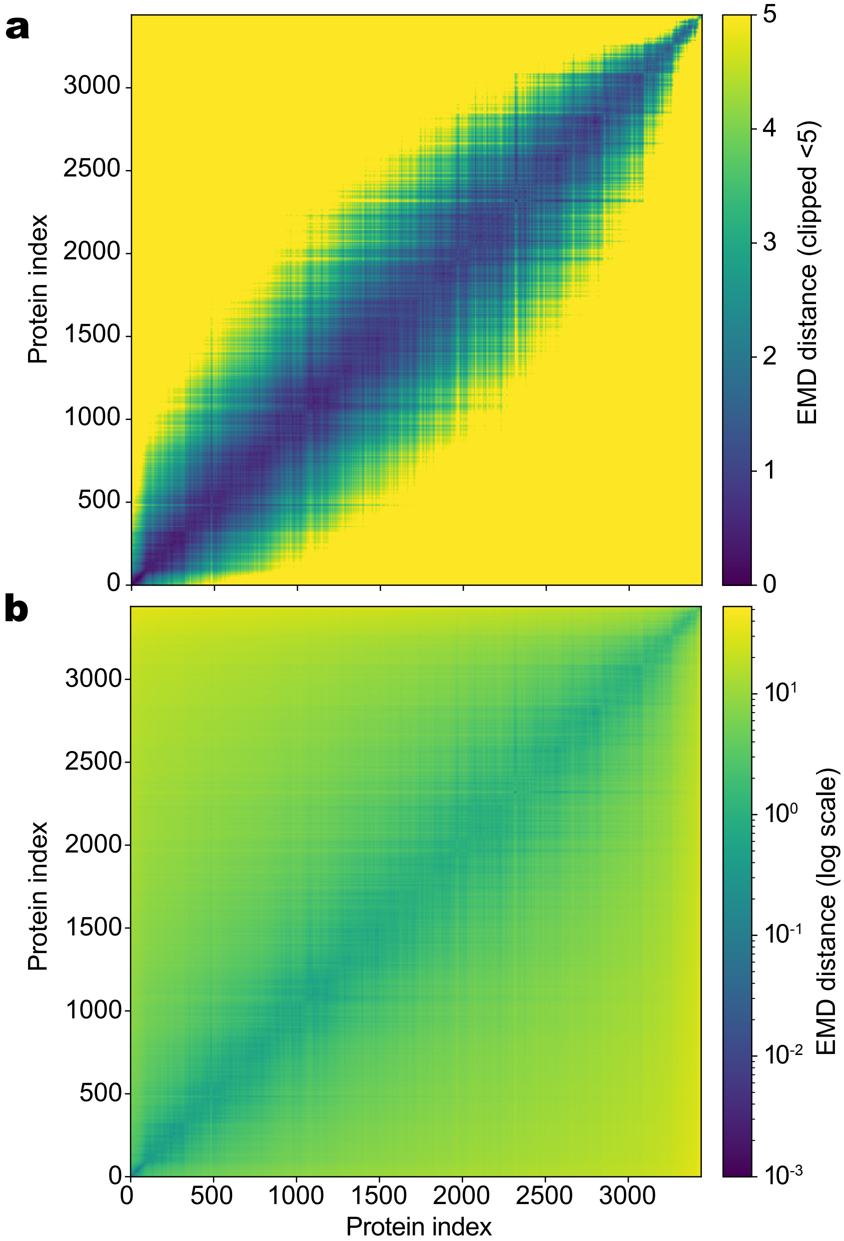


**Supplementary Fig. 14: Pairwise Earth Mover's Distance (EMD) between protein conductance distributions.** Each heatmap shows the EMD between all protein distributions in the dataset, sorted according to the protein mass. **a,** Linear colormap clipped between 0 and 5 to highlight the majority of values. **b,** Logarithmic colormap to visualize the full range of EMD values, including small distances. Color bars indicate the EMD values.

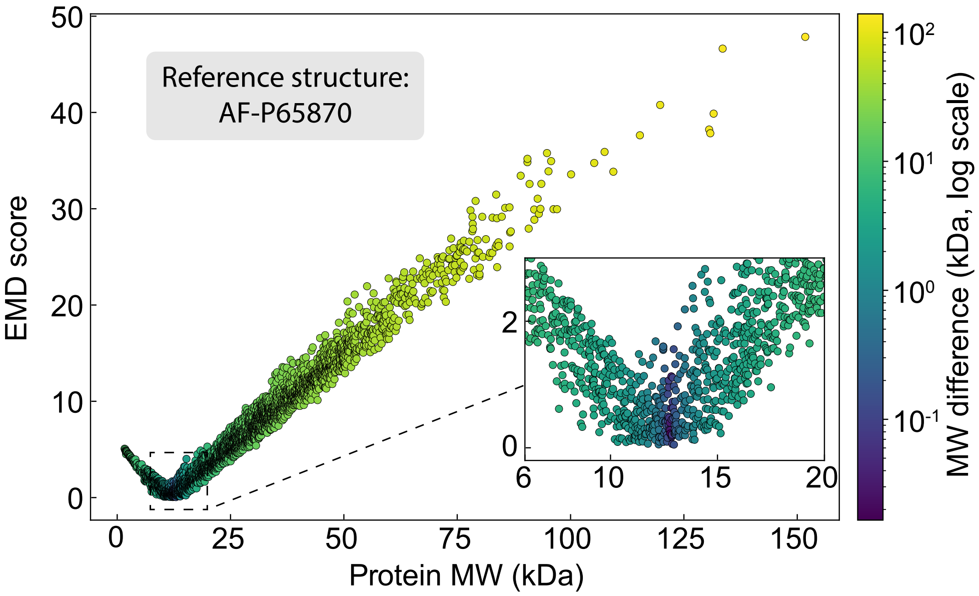


**Supplementary Fig. 15: EMD versus protein mass for all proteins relative to reference protein AF-P65870**. Proteins are sorted by increasing mass along the x-axis, and each point is colored according to the absolute mass difference from the reference protein on a logarithmic scale. The inset (bottom right) magnifies the 6–20 kDa mass range to show the variation in EMD for proteins in this subset.

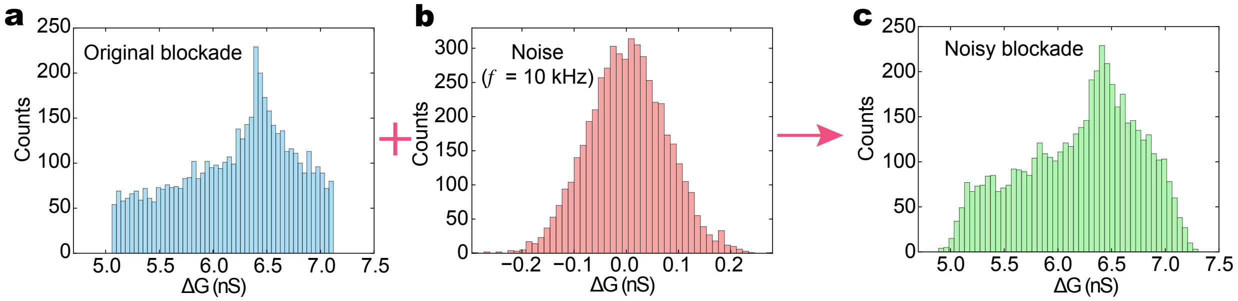


**Supplementary Fig. 16: Noise addition to a protein blockade distribution.** **a,** Distribution of blockade conductance for the AF-P65870 protein in the absence of noise. **b,** Histogram of the Gaussian noise. The histogram's amplitude corresponds to experimental noise at 10 kHz.[14] **c,** Blockade conductance histogram in the presence of the 10 kHz noise. The noisy distribution was obtained by adding stochastic Gaussian noise directly to the raw blockade samples. Specifically, for each original blockade of 5,000 samples, a noise vector of the same length was drawn from a normal distribution with mean 0 and standard deviation corresponding to the noise amplitude ($\sigma_G$), and added pointwise to the original signal. The histogram was then computed from these noisy traces using a bin size of 50.

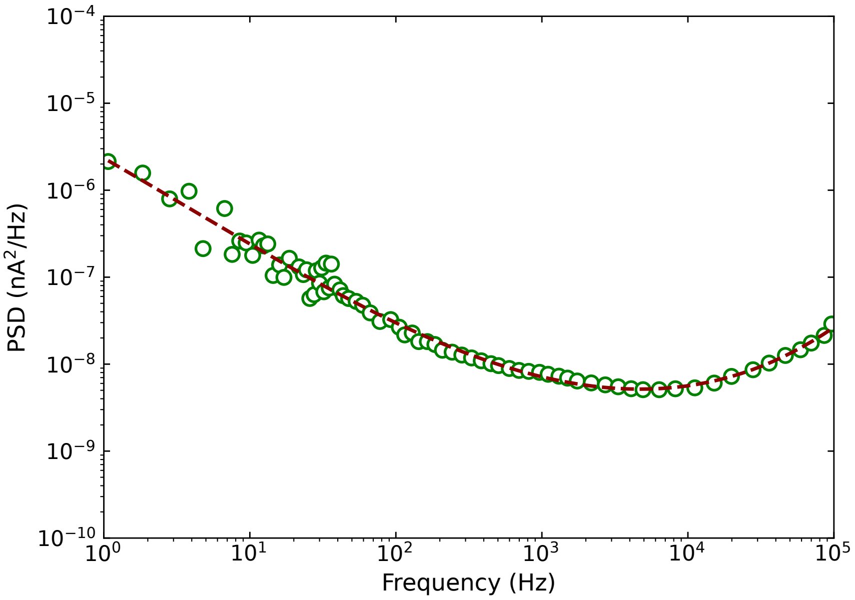


**Supplementary Fig. 17: Experimentally determined noise power spectral density of a protein blockade signal.** White-filled circles with green edges represent the experimental data points collected for the NEOtrap setup.[14] A 4th-degree polynomial fit on the log–log scale (dark red dashed line) captures the frequency dependence of the PSD and allows interpolation across the measured frequency range.

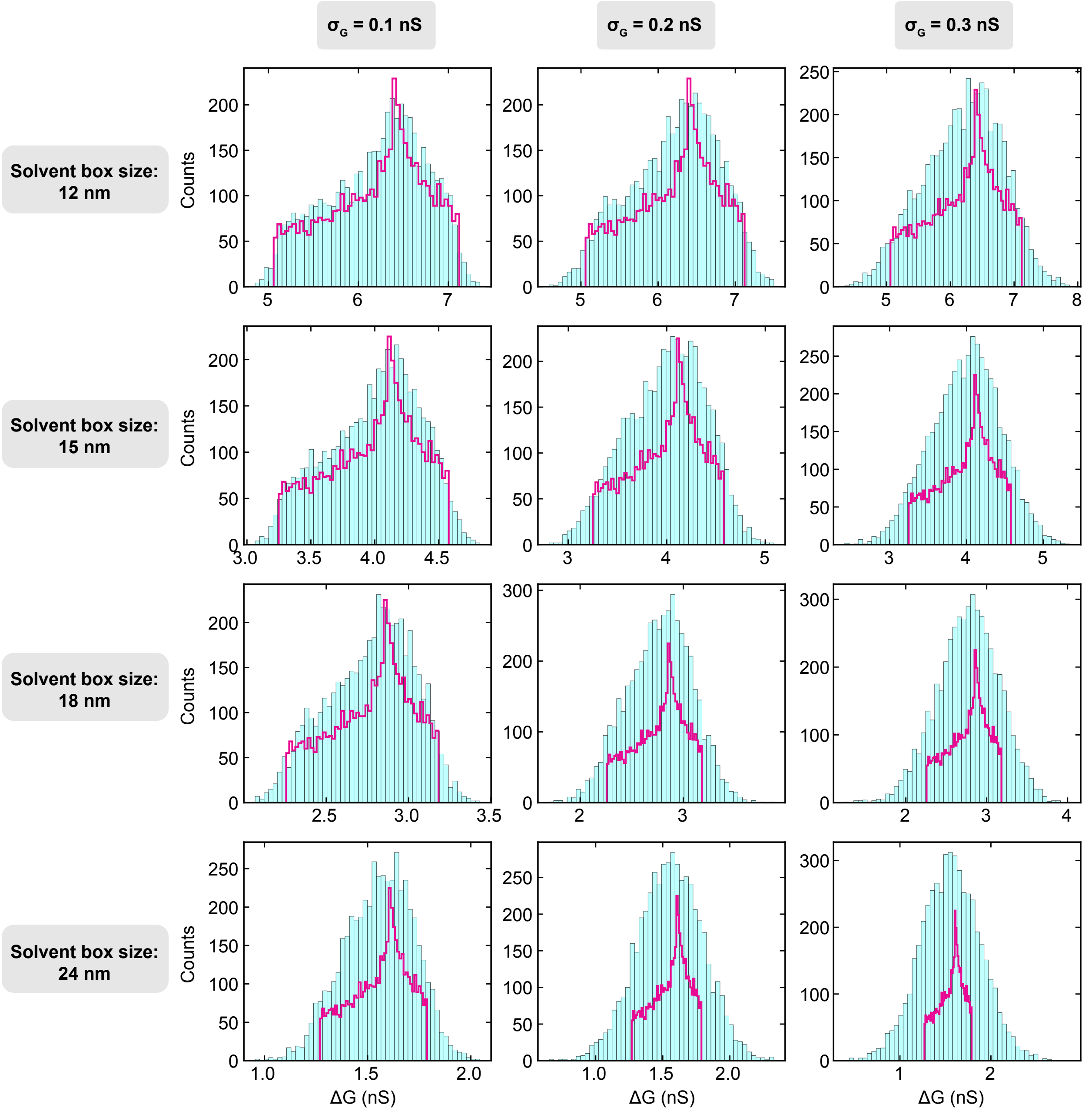


**Supplementary Fig. 18: Effect of additive noise on blockade conductance distributions for nanopores of different size.** Each row corresponds to the specified nanopore size (12, 15, 18, and 24 nm) and each column represents an increasing noise amplitude ($\sigma_G = 0.1$, 0.2, and 0.3 nS). The blue outlines show the blockade conductance distributions of the AF-P65870 protein in the absence of noise. The filled (green) histograms show the histograms after addition of the Gaussian noise. The nanopore size was incorporated in the blockade current calculation assuming a cubic geometry of the nanopore volume. The blockade current distribution computed using a 12 nm size volume was used to compute the blockade currents for other nanopore sizes by adding additional bulk conductance volumes to the 12-nm cube region and accounting for their resistance at the level of resistors model. The noise amplitude was assumed to be independent of the nanopore size.

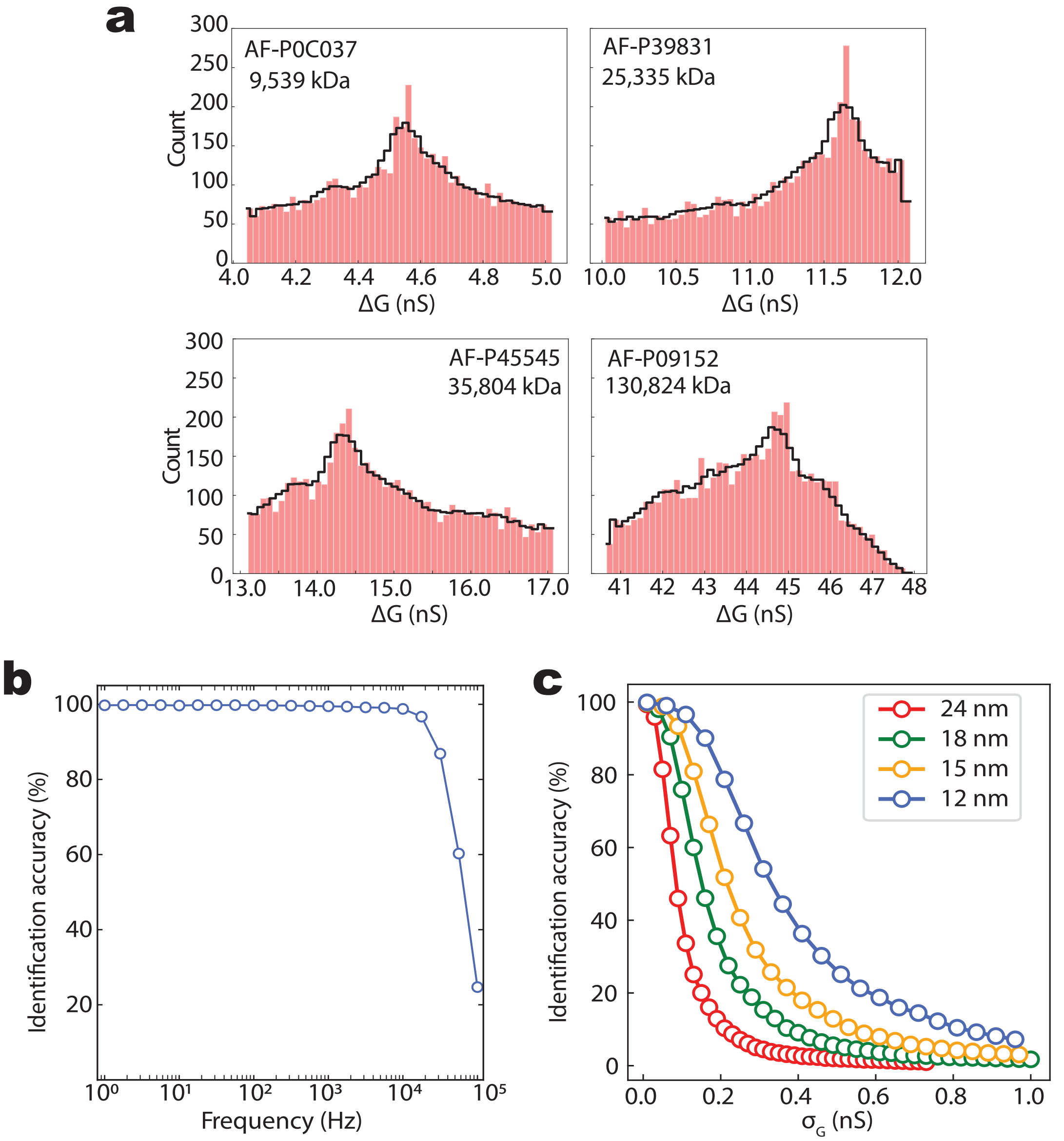



**Supplementary Fig. 19: Protein identification using smoothed conductance distributions.** **a,** Smoothed conductance distributions of four representative proteins of increasing molecular weight. The smoothing was performed by applying a moving average over four neighboring bins (two on each side). The first two and last two bins were unchanged. **b,** Identification accuracy of the smoothed distribution library as a function of noise frequency for a 12 nm nanopore. **c,** Protein identification accuracy using smoothed distributions as a function of noise amplitude ($\sigma_G$) added to the conductance signal for several effective nanopore dimensions.

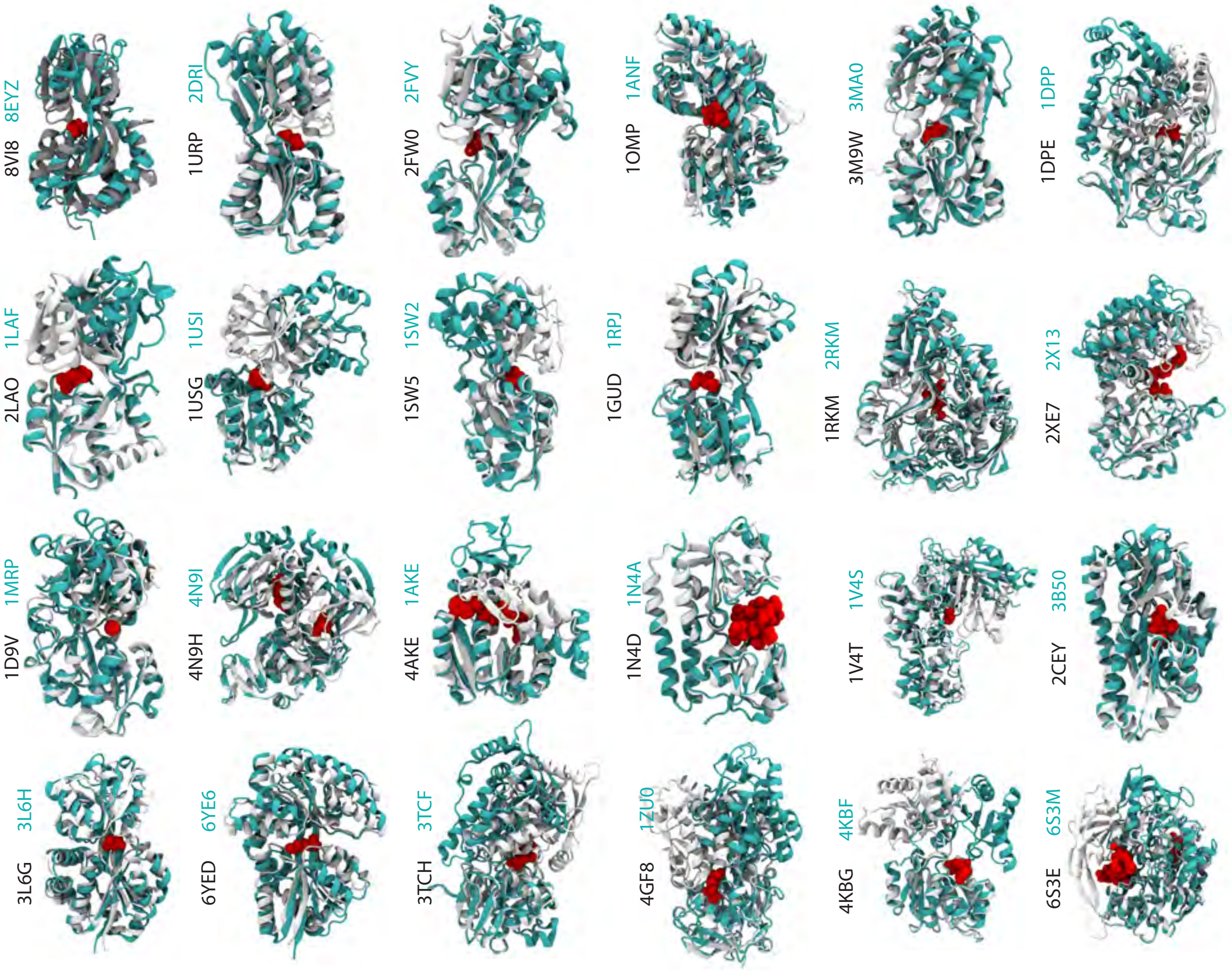



**Supplementary Fig. 20: Twenty four apo-holo protein pairs used for the calculations of blockade conductance distributions.** Ligands are shown in red, apo conformations in cyan, and holo conformations in white. The scale of representation varies across the panels.

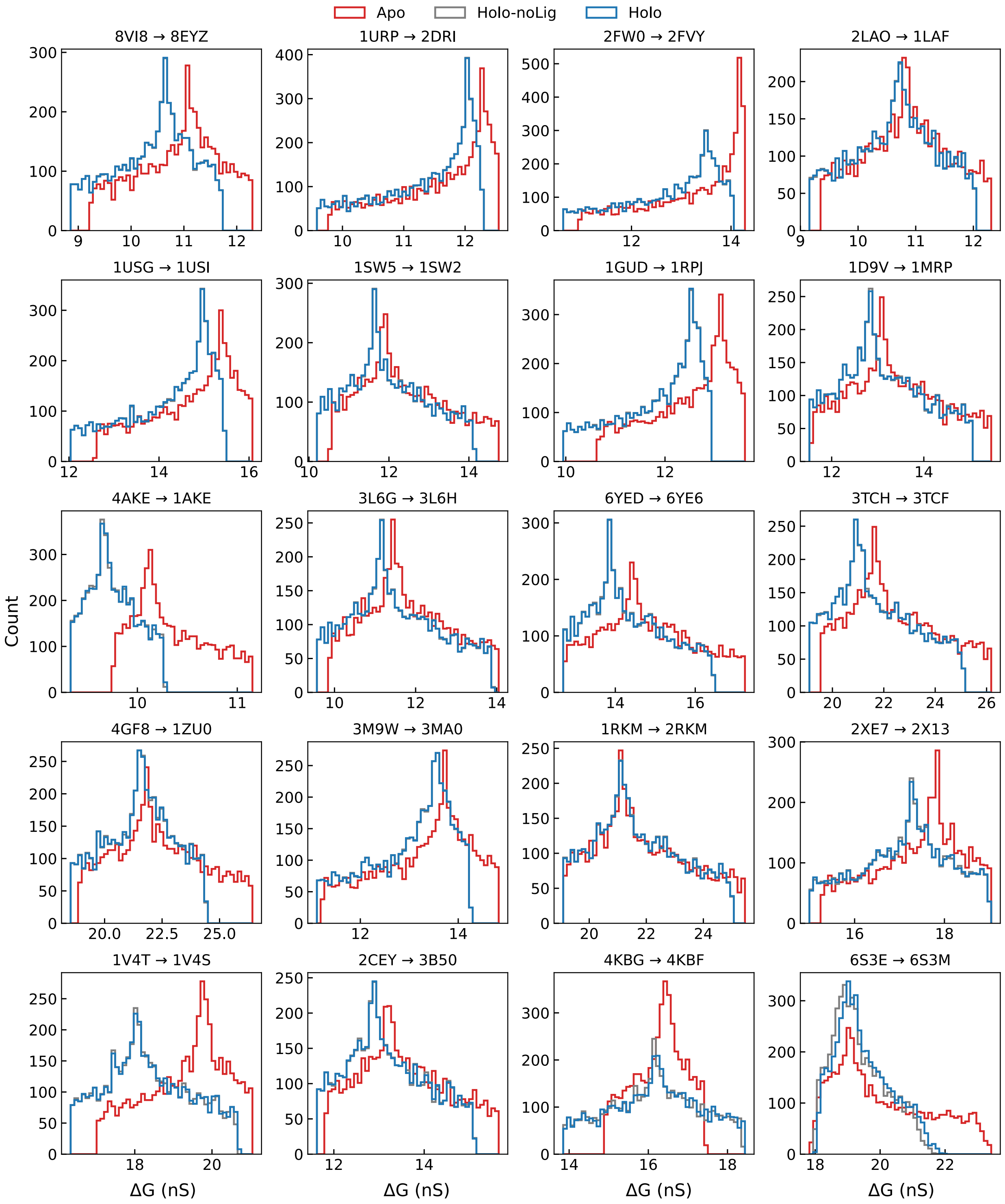



**Supplementary Fig. 21: Blockade conductance distributions for twenty apo-holo protein pairs.** Each panel shows the single-molecule blockade conductance histogram for the apo state (red), the holo state (blue), and the holo structure with the ligand computationally removed (gray). The distributions for four additional apo-holo pairs are shown in Fig. 4a.

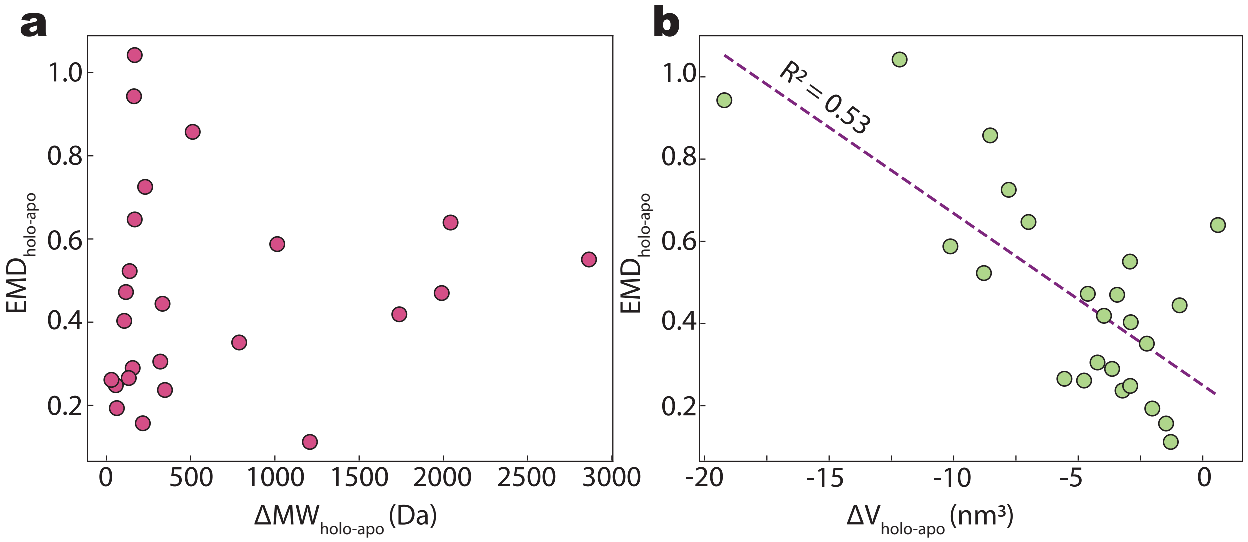


**Supplementary Fig. 22: Correlation of apo-holo distinguishability with molecular weight and volume differences.** EMD between apo and holo conductance distributions plotted against the molecular weight (panel a) and the molecular volume (panel b) difference of each apo-holo pair.

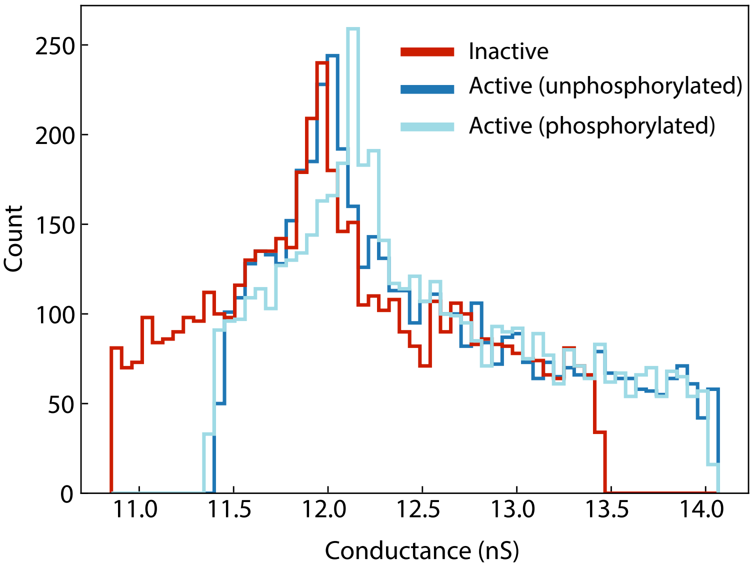


**Supplementary Fig. 23: Effect of phosphorylation on the blockade distribution of active and inactive Src kinase.** The influence of $Y_{416}$ phosphorylation was evaluated by computing the blockade conductance distributions for the active state of Src kinase in both phosphorylated and unphosphorylated forms.

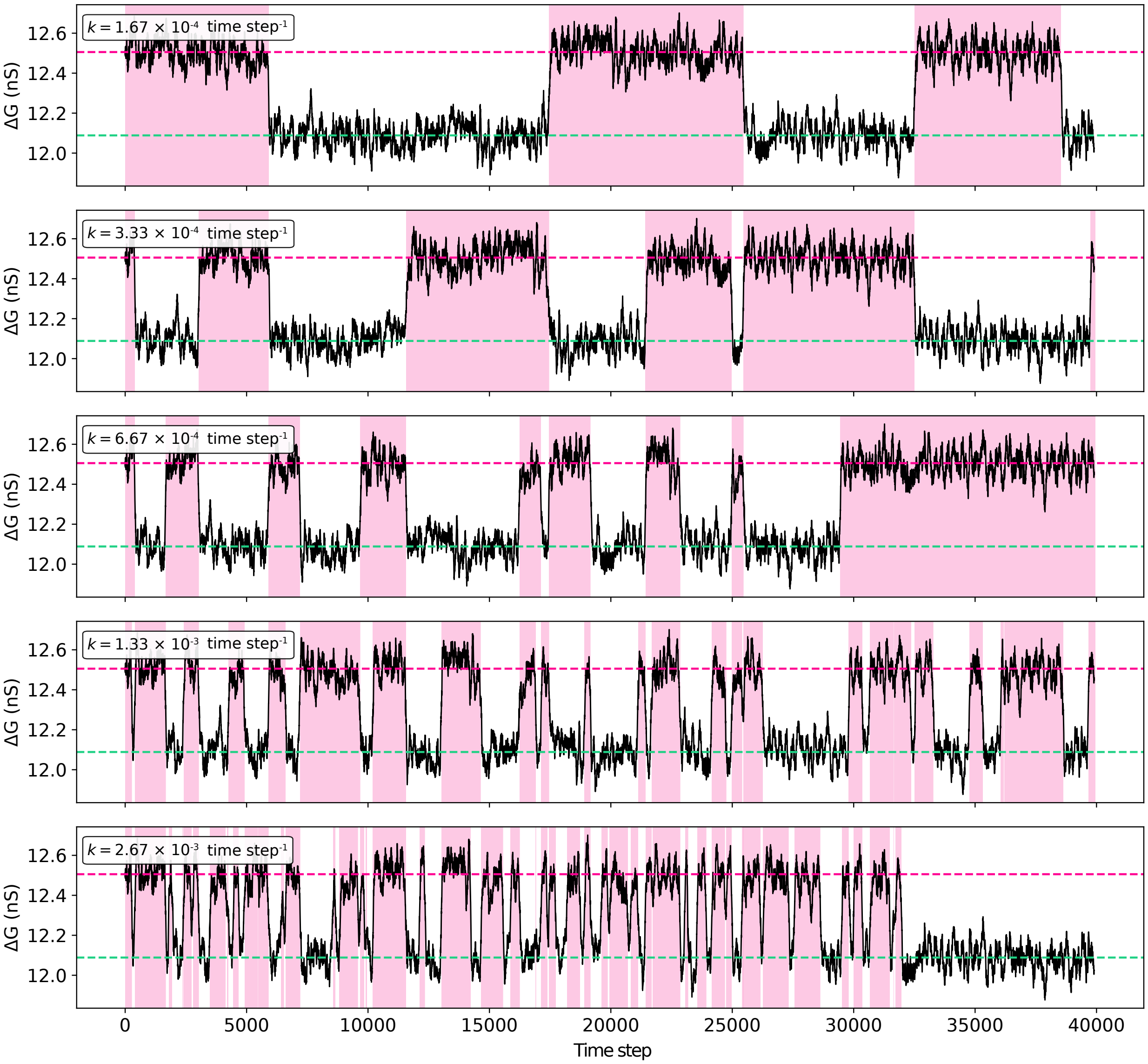


**Supplementary Fig. 24: Effect of conformational switching on conductance blockade trajectory.** Synthetic conductance blockade trajectories generated by stochastic switching between active and inactive conformations of Src kinase modeled using a symmetric two-state Markov (reaction-rate) model. Each panel corresponds to a different switching rate $k$. At each time step of the synthetic trajectory, the Src kinase adopts a random orientation with respect to the applied electric field. Shaded backgrounds indicate the underlying conformational state (active, pink; inactive, white). Black traces correspond to the moving-averaged signal (filter window = 101 points). Dashed horizontal lines denote the mean blockade conductance levels of the active (red) and inactive (blue) states.

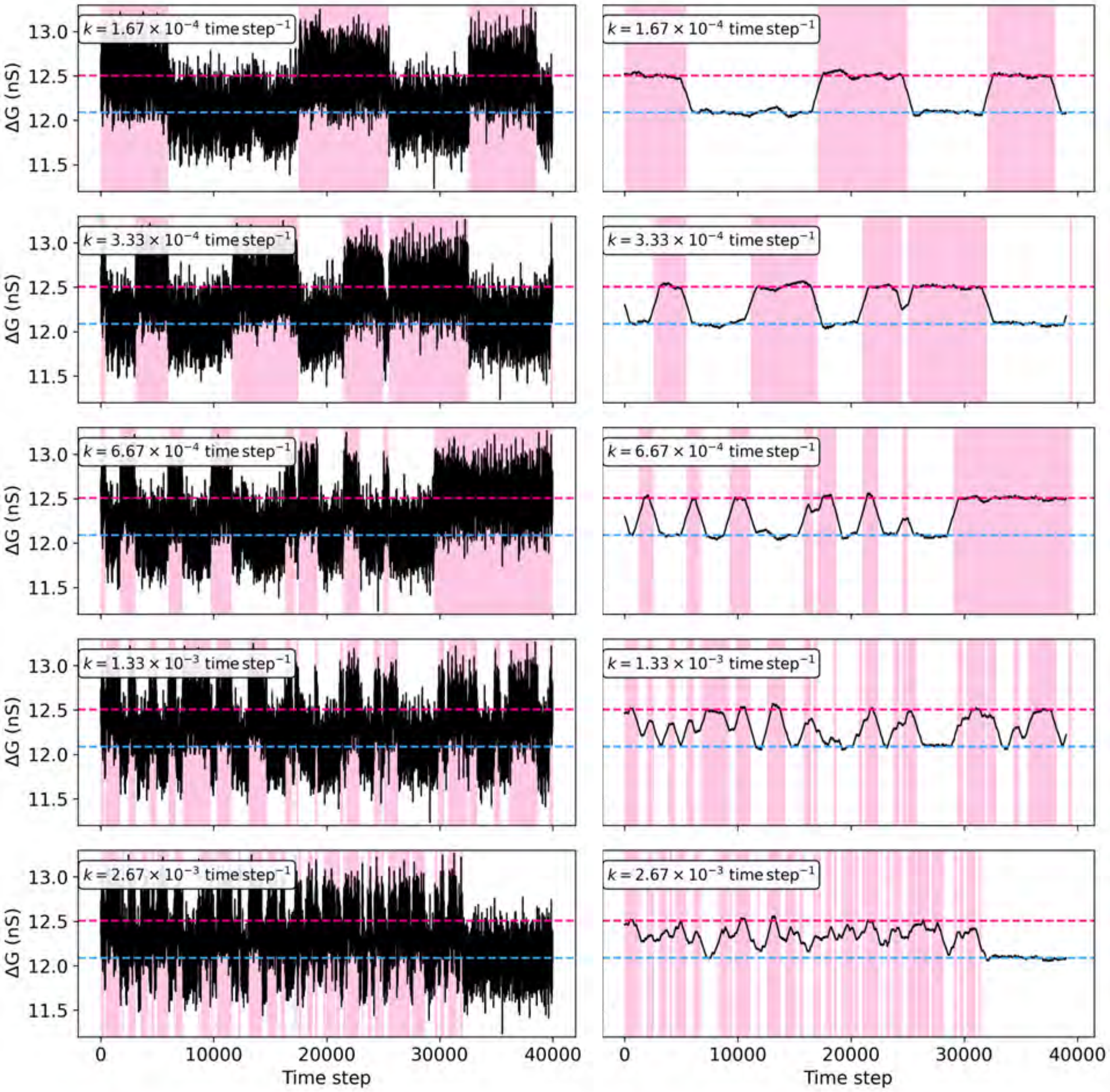


**Supplementary Fig. 25: Effect of conductance sampling rate on resolving conformational states of Src kinase.** Synthetic conductance blockade trajectories generated by stochastic switching between active and inactive conformations of Src kinase modeled using a symmetric two-state Markov model. Data in the two columns display the same blockade conductance trajectory using different filter windows. The data in the left and right columns were averaged over 11 and 1001 instantaneous conductance values, respectively. Shaded backgrounds indicate the underlying conformational state (active, pink; inactive, white). Dashed horizontal lines denote the mean blockade conductance levels of the active (red) and inactive (blue) states. Increasing the integration window suppresses high-frequency noise but reduces temporal resolution, impacting accurate identification of rapid conformational transitions.
